# Shared dominant and distinct higher-order neural response patterns in autism during naturalistic viewing

**DOI:** 10.64898/2026.12.27.776933

**Authors:** Jitong Wu, Wenwen Zhao, Haozhi Wang, Mei Wang, Tingting Ma, Shuyan Yu, Fang Wang, Aihua Cao, Xiaoyue Wang, Linghua Kong

## Abstract

Reduced neural synchrony during naturalistic processing is a prominent feature of autism spectrum disorder (ASD), yet its underlying spatial organization remains poorly understood. Do children with ASD respond less consistently within shared neural response configurations, or does reduced synchrony reflect a different organization of stimulus-driven neural activity? To distinguish these possibilities, we analyzed electroencephalography (EEG) recorded from 20 children with ASD and 20 typically developing (TD) children during naturalistic cartoon viewing. Inter-subject correlation (ISC) revealed reduced neural synchrony in ASD. We then combined pooled and group-specific reliable components analysis (RCA) to determine whether this reduction occurred within shared or differentiated spatial response configurations. Pooled RCA revealed reduced synchrony in ASD across the first two components, whereas group-specific RCA uncovered a component-dependent organization. The dominant response mode exhibited strong cross-group spatial correspondence despite reduced temporal synchrony in ASD, with no significant advantage of diagnosis-matched spatial filters. In contrast, two other reliable response modes emerged in TD but not ASD children and exhibited weaker cross-group spatial correspondence. Simulations further demonstrated that pooled RCA effectively recovered shared spatial patterns but increasingly obscured spatial differentiation as the underlying group-specific patterns diverged. Together, these findings reveal that altered neural synchrony in ASD is not characterized by a uniform reduction in response reliability or a global reorganization of spatial response patterns. Rather, shared dominant spatial organization coexists with reduced temporal convergence and differentiation in the organization of additional reliable response modes. This dissociation provides a multidimensional framework for understanding neural heterogeneity in ASD during naturalistic processing.

**Highlight:**

- Reduced neural synchrony in autism coexists with shared dominant spatial patterns.
- Additional reliable response modes show group-specific spatial organization.
- Neural heterogeneity in autism spans temporal and spatial response dimensions.
- Separate RCA improves spatial-pattern recovery as group differences increase.

## 1 Introduction

Autism spectrum disorder (ASD) is characterized by heterogeneity in social communication, sensory responsivity, restricted interests and developmental trajectories (American Psychiatric Association, 2013; Catherine Lord et al., 2012). This heterogeneity also extends to brain organization. For example, individualized functional-connectivity patterns and greater spatial variation in cortical networks were found in ASD (Benkarim et al., 2021; Hahamy et al., 2015). Large-scale analyses further highlighted this neural heterogeneity by identifying multiple reproducible brain–behaviour associations rather than a single connectivity profile characteristic of ASD (Buch et al., 2023). These findings suggest that group-level averages may obscure meaningful variation in neural organization and motivate approaches that examine both extent to which neural responses are shared across individuals and how their underlying organization may differ between populations.

Naturalistic paradigms provide a useful setting for examining this variability because participants experience the same continuous stimulus while processing evolving sensory, linguistic, affective, and social information (Hasson et al., 2008, 2004; Vanderwal et al., 2019). Inter-subject correlation (ISC) quantifies the temporal similarity of neural responses across participants experiencing the same stimulus sequence (Nastase et al., 2019). In EEG, ISC is sensitive to attention and narrative coherence (Dmochowski et al., 2012; Ki et al., 2016). Naturalistic studies have reported reduced neural synchrony and more idiosyncratic neural responses in individuals with ASD, including children (Bolton et al., 2020a; Lyons et al., 2020; Ou et al., 2022; Wagner et al., 2025). Greater idiosyncrasy in neural responses has also been associated with poorer social comprehension (Byrge et al., 2015). Importantly, differences in neural synchrony between individuals with and without ASD depend on both stimulus content and the brain networks involved (Bolton et al., 2020b; Ou et al., 2022), suggesting that the reduced synchrony may not reflect a uniform alteration of neural response in ASD.

However, reduced ISC alone provides limited insight into the nature of neural differences between ASD and TD individuals. The reduced ISC is compatible with at least two nonexclusive possibilities. First, ASD and TD children may exhibit similar spatial response patterns, but the neural responses associated with these patterns may be less synchronized across ASD children. Second, the spatial patterns underlying reliable neural responses may themselves differ between groups. The former hypothesis should preserve cross-group correspondence of dominant spatial response patterns despite reduced ISC, whereas the latter should yield more group-sensitive spatial solutions. We therefore proposed that common sensory constraints might preserve dominant stimulus-locked responses across groups, whereas additional response modes could be more sensitive to group-specific differentiation arising from differences in attention allocation, temporal alignment, or interpretation of complex naturalistic information. Distinguishing these possibilities is essential for understanding whether neural heterogeneity in ASD reflects variability in the expression of shared neural response patterns, differences in their underlying spatial organization, or both.

Addressing this question requires an approach that allows us to examine both the spatial patterns of neural responses and the degree to which these responses are synchronized across individuals. Reliable components analysis (RCA) provides a direct approach to this task because it identifies linear combinations of EEG electrodes that maximize covariance across participants or repeated observations (Dmochowski et al., 2015, 2012). The resulting components can be ranked by reliability, and their ISC can be measured across a stimulus or tracked over time (Kaneshiro et al., 2024, 2020). Importantly, RCA can be performed either across all participants (pooled RCA) or separately for each group (group-specific RCA). Pooled and group-specific RCA address different but complementary questions. Pool RCA provides a common spatial coordinate system in which ASD and TD participants can be compared along identical response axes. In contrast, group-specific RCA allows each group to determine its own reliability-maximizing spatial filters. When the underlying spatial response patterns are shared, pooling may improve estimation precision; when they differ, separate estimation may preserve group-specific structure more faithfully. Spatial-pattern correspondence can then quantify the similarity of the fitted sensor-space activation patterns, while bidirectional cross-projection tests how well spatial filters derived from one group capture reliable neural activity in the other.

We examined whether reduced neural synchrony in children with ASD reflects reduced temporal similarity with shared spatial response patterns, greater group-specific differentiation in sparial response organization, or both. We first assessed group differences in sensor-space ISC and in a diagnosis-blind pooled RCA space, and then performed RCA separately within each group to examine within-group component reliability, cross-group spatial-pattern correspondence, and bidirectional filter transfer. Controlled simulations established how pooled and separate RCA recover underlying response patterns when the generating structures are shared, partly differentiated, or distinct. To further characterize the context dependence of neural synchrony, we examined its temporal dynamics, participant-level response dispersion, and associations with stimulus features during cartoon viewing. Finally, an auditory poetry condition provided a test of whether the observed reliability extend to different stimulus contexts.

## 2 Methods

### 2.1 Participants and experimental conditions

The study involved 20 children with ASD (17 males, 3 females; mean age = 6.65 years, SD = 3.38) and 20 age-matched TD children (11 males, 9 females; mean age = 5.68 years, SD = 1.75; *t* (38) = 1.15, *p* = 0.259). Autism diagnoses followed DSM-5 criteria (American Psychiatric Association, 2013) and were confirmed with the Autism Diagnostic Observation Schedule, Second Edition (ADOS-2) (Catherine Lord et al., 2012), administered by research-reliable clinicians. Clinical characterization included Childhood Autism Rating Scale (CARS) (Schopler et al., 1980), Aberrant Behavior Checklist (ABC) (Aman et al., 1985), Social Responsiveness Scale (SRS) (Constantino et al., 2003). Exclusion criteria included uncorrected visual or hearing impairment and neurological disorders, including epilepsy or traumatic brain injury. TD children had no personal or first-degree family history of autism or another neurodevelopmental disorder.

Participants were recruited through community advertisements, pediatric clinics, and autism support organizations. Legal guardians provided written informed consent, and children provided verbal assent. The Institutional Review Board of Shandong University School of Basic Medical Sciences approved the protocol, which followed the Declaration of Helsinki. Sample characteristics are summarized in Table 1.

**Table 1.** Sample Characteristics.

| Characteristic | ASD, n = 20 | TD, n = 20 | *p* Value |
|---|---|---|---|
| Age | 6.65 (3.38), n=20 | 5.67 (1.75), n=20 | 0.261 |
| ADOS Scores | 18.17 (5.46), n=12 | NA | NA |
| CARS Scores | 32.77 (1.79), n=13 | NA | NA |
| ABC Scores | 27.60 (21.57), n=10 | NA | NA |
| SRS Scores | 63.33 (22.76), n=12 | NA | NA |

### 2.2 Experimental stimuli and procedure

#### 2.2.1 Cartoon viewing

During the cartoon condition, participants passively viewed a Peppa Pig clip presented at 24 frames per second on a Lenovo monitor with a resolution of 1,920 × 1,080 pixels and a refresh rate of 60 Hz. The clip followed a continuous narrative involving multiple characters, social interactions, emotional events, speech, environmental sounds, and background music. Participants sat approximately 100 cm from the screen in a dimly lit, sound-attenuated room. Audio was delivered through built-in calibrated loudspeakers at a level that each participant found comfortable. Participants were instructed to watch and listen without making an overt response.

#### 2.2.2 Poetry listening

During the poetry condition, participants listened to 30 poems (Teng et al., 2020). The presentation order of the poems was randomized independently for each participant, and the poems were divided evenly across three blocks. Each trial began with a central fixation cross displayed for a randomly selected interval of 2.5 to 3.5 s. The fixation cross remained on screen while the same recording was played twice consecutively, separated by a 1-s interval. A 14-s rest period followed each of the first two blocks.

A research assistant remained in the testing room throughout both conditions. The session could also be observed through a one-way mirror.

### 2.3 EEG acquisition and preprocessing

Continuous EEG was recorded with a 64-channel actiCHamp system (Brain Products GmbH, Gilching, Germany) using the extended international 10-20 montage. Signals were sampled at 500 Hz and referenced online to Cz; electrode impedances were maintained below 50 kΩ. Preprocessing was performed using EEGLAB v2025.0.0 (Delorme and Makeig, 2004) in MATLAB R2025a (The MathWorks Inc., 2025). First, the continuous data were highpass (0.5 Hz) and lowpass (45Hz) filtered using finite-impulse-response filters. Then, we used the PREP pipeline to remove line noise and identified bad channels (Bigdely-Shamlo et al., 2015). Independent component analysis (ICA) was computed to identify and remove components associated with eye blinks, saccades, electrical line noise, and heartbeat artifacts. The dimensionality of the components was reduced to 10 principal components after Principle Component Analysis (PCA) reduction. The remaining data were decomposed into independent components using the *runica* algorithm (EEGLAB function), with ICLabel (Pion-Tonachini et al., 2019). Based on the ICA components time course and scalp topographies, noisy components, like eye-components, muscle, etc., were visually determined and excluded. Bad channels were interpolated with spherical splines (Perrin et al., 1989). Rejected samples were marked as missing (NaN) to preserve timing, then data was re-referenced to common average reference. For poetry, epochs were reconstructed from event markers, aligned by poem identity and repetition, baseline corrected and resampled to 100 Hz. Missing-data statistics are summarized in Supplementary Table 1

### 2.4 Analysis overview

We first tested ISC at the sensor level and in a diagnosis-blind common RCA space to determine whether group differences were evident independently of group-specific spatial solutions. RCA was then fitted separately in ASD and TD participants to characterize within-group reliability, spatial response patterns, cross-group filter transfer, temporal dynamics, and inter-individual variability. Simulations evaluated the conditions under which separate RCA provides more accurate recovery of group-specific spatial structure than pooled estimation. Audiovisual stimulus features were used to characterize temporal variation in ISC, and poetry listening provided a cross-stimulus test of the observed response organization. Participants served as the independent units of empirical inference, whereas independently simulated datasets served as the units of simulation inference.

#### 2.4.1 Reliable components analysis

All EEG recording was restricted to the shortest duration shared by all retained participants. For the RCA calculation, samples marked as missing during artifact rejection were set to zero at their original temporal positions (Kaneshiro et al., 2024). Data were organized as time × channels × participants and analyzed with custom MATLAB code adapted from the RCA implementation (https://github.com/kaneshiro/rca). We retained the first three reliability-ranked components for comparison.

To assess group differences in neural response reliability within a common spatial framework, we first performed RCA on data pooled across all participants, irrespective of diagnostic group. EEG recordings from both groups were then projected onto the common spatial filters, and pairwise ISC was calculated within each group for each component. Group differences in ISC were evaluated using 9,999 permutations of participant group labels. To assess robustness to missing-data handling, the analysis was repeated using zero-filling and linear interpolation. Additional duration-sensitivity analyses repeated the group-specific RCA after restricting the analysed interval to the starting, central, or ending 50% or 75% of the shared recording. These analyses assessed whether group differences in ISC and spatial-pattern correspondence depended on missing-data treatment or the specific temporal segment analysed. Finally, we compared mean sensor-space ISC across all channels with the same participant-label procedure.

To examine whether reliable neural responses differed in their spatial organization between groups, we performed RCA separately on the ASD and TD datasets, yielding group-specific spatial filters that maximized inter-subject covariance relative to within-subject covariance (Dmochowski et al., 2015; Kaneshiro et al., 2024).

#### 2.4.2 Within-group component reliability

Within-group component reliability was evaluated using refitted surrogate null distributions. For the cartoon data, 500 phase-randomized surrogate datasets were generated separately within each group (Theiler et al., 1992). RCA was re-estimated for every surrogate dataset so that the null distribution included uncertainty associated with fitting the spatial filters. For each component, the observed ISC was compared with its refitted surrogate distribution. Plus-one permutation p values were calculated and adjusted across RC1–RC3 using the Benjamini–Hochberg procedure (Benjamini and Hochberg, 1995a; Phipson and Smyth, 2010). Components with an adjusted *p*<0.05 were classified as reliable. This procedure tested within-group stimulus-locked reliability at each fitted component rank.

#### 2.4.3 Spatial-pattern correspondence

Sensor-space configurations were computed from the spatial filters (Haufe et al., 2014; Parra et al., 2005). As component polarity is arbitrary, correspondence between group-derived patterns was quantified using absolute Pearson correlations followed by one-to-one component matching. Components estimated separately in the ASD and TD groups were matched one-to-one to maximize overall spatial correspondence. This analysis tested whether reliable activity in the two groups was supported by similar sensor-space configurations, independently of differences in the magnitude of ISC. Participant-bootstrap stability of the activation patterns was evaluated using 1,000 resamples within each group. RCA was refitted in every bootstrap sample, and the resulting components were matched to the corresponding full-sample solutions. Bootstrap distributions were used to quantify cross-group pattern correspondence and within-group pattern stability.

### 2.5 Bidirectional cross-projection and reliability-spectrum tests

Cross-projection was used to assess the extent to which each group-specific spatial filter captured reliable neural responses within and across diagnostic groups. ASD-derived and TD-derived spatial filters were each applied to both datasets. For each component, we first computed a directional ISC contrast as the difference between ISC in the native group (from which the filter was obtained) and ISC in the other group. Statistical significance was assessed using 5,000 permutations of participant group labels while keeping the spatial filters fixed and preserving the original group sizes. Within-group ISC was recomputed for each permutation, and p values were calculated using plus-one correction (Phipson and Smyth, 2010). Multiple comparisons across the six filter-by-component tests were corrected using Benjamini–Hochberg correction (Benjamini and Hochberg, 1995b; Phipson and Smyth, 2010).

To examine whether the transferability of spatial filters differed between groups , we then calculated a difference-in-differences statistic comparing the native-minus-other ISC contrast for TD-derived filters with that for ASD-derived filters. For this test, both group-specific RCA models were refitted under each of 999 label permutations before cross-projection, with a maximum statistic correction across RC1–RC3 to control the family-wise error. A parallel refitted permutation test directly compared the ASD and TD reliability spectra across component ranks using the same maximum-statistic correction. Pattern correspondence therefore quantified similarity between fitted sensor configurations, whereas cross-projection and reliability-spectrum tests quantified differential expression and rank-wise group differences, respectively.

### 2.6 Inter-subject correlation

For each component, full-duration ISC was calculated for each participant by averaging the Pearson correlations between their projected time series and those of all other participant in the same group. Group comparisons were based on participant-level ISC values rather than individual pairwise correlations, as correlations involving the same participants are statistically dependent (Chen et al., 2016).

Time-resolved ISC was calculated using a 1-s window (100 samples) with a step-size of 0.2-s (20 samples), yielding one within-group ISC value per participant for each window. Group differences were tested using a two-sided cluster-based procedure with 1,000 permutations of participant group labels (Maris and Oostenveld, 2007). Windows entered clusters at a pointwise threshold of *p* < 0.05. Cluster-level significance was assessed against the permutation-based null distributions, controlling the family-wise error rate at 0.05 across time windows within each component.

### 2.7 Participant-level trajectory dispersion

Response dispersion was quantified using correlation distance (i.e., 1-*r*), where *r* was the Pearson correlation between the projected neural responses of two participants (Kriegeskorte et al., 2008). For the global analysis, the RC1 to RC3 time series were concatenated into a single response vector per participant without additional component-wise standardization. This fixed-rank summary included all three fitted components, with contributions determined by their relative amplitudes. Component-specific analyses used each projected time series separately.

Group differences in response dispersion was qualified by subtracting the mean within-group correlation distance of the ASD group from that of the TD group. Two-sided inference used 10,000 participant-label permutations, preserving group sizes and recomputing within-group distances after each shuffle. Permutations were performed at the participant level rather than the pairwise level to account for the statistical dependence involving the same participants (Chen et al., 2016). Plus-one *p* values were calculated, and the Benjamini-Hochberg correction was applied across the three component-specific tests. The global concatenated-response test was evaluated separately.

### 2.8 Audiovisual stimulus-feature extraction

We extracted auditory and visual descriptors to characterize stimulus properties associated with time-resolved ISC during cartoon viewing (Hu and Mohsenzadeh, 2025; Liang et al., 2018). Auditory features included amplitude-envelope, spectral, pitch, speech-activity, source-amplitude, and transcript-derived measures. Visual features included motion, luminance, spatial-frequency, scene-change, colour, and saliency measures. All auditory and visual descriptors were interpolated to the stored ISC timestamps. ASD and TD data were restricted to their common temporal interval and referenced to the same timestamp grid. Feature values represented interpolated stimulus estimates at each ISC timestamp rather than averages across the corresponding 1s ISC windows. Full feature definitions and extraction procedures are provided in the Supplementary Methods.

### 2.9 Stimulus-feature enrichment during group-difference periods

We next asked whether particular stimulus descriptors were systematically elevated or reduced during intervals in which TD and ASD ISC differed. Component-specific masks were defined from the significant time-resolved ISC clusters and held fixed during inference. Each feature was standardized across the aligned stimulus series, and enrichment was calculated as its mean standardized value within the relevant mask. The complete feature matrix was circularly shifted 10,000 times relative to the fixed masks, with all features shifted jointly to preserve their temporal autocorrelation and cross-feature dependence. Shifts close to the original alignment were excluded to avoid near-zero temporal offsets. Two-sided p values compared the observed deviation from the shift-distribution mean with the corresponding permutation distribution. Benjamini–Hochberg correction was applied across valid enrichment tests, and a maximum-statistic procedure provided family-wise-error control across the same feature set.

### 2.10 Prediction of ISC dynamics

We tested whether audiovisual stimulus descriptors predicted time-resolved ISC separately for each group and component using conventional regression and temporal sequence models. Predictive performance was evaluated using chronological held-out data, with preprocessing and feature standardization estimated within the corresponding training partitions. Temporal convolutional networks and long short-term memory networks were additionally used to model short-range temporal dependencies.

Both synchronous and lag-adjusted feature representations were evaluated. In the lag-adjusted representation, each stimulus feature was shifted within ±2 s according to the lag yielding the largest absolute cross-correlation with ISC before construction of the model input sequences. Full model specifications and validation procedures are provided in the Supplementary Methods.

### 2.11 Poetry cross-stimulus analysis

Poetry listening tested whether the organization observed during cartoon viewing recurred during a second, purely auditory stimulus in the same cohort. We examined the recurrence of reliable group-specific components, the autism versus typically developing difference in a diagnosis-blind pooled space, the held-out performance of separate and pooled RCA, and the preservation of cross-group component organization. RCA was fitted anew to the poetry data, making this a test of cross-stimulus recurrence rather than direct transfer of the cartoon-derived filters.

The data were organized across 30 poem identities and 64 channels. Poetry RCA followed the same estimation logic as the cartoon analysis. Projections were calculated when at least 80% of the absolute filter weight was available. Within-group reliability was tested using 500 circular-shift datasets, with RCA refitted for every surrogate and maximum-statistic correction applied across components (Dmochowski et al., 2015). Label-blind pooled comparisons used participant-level leave-one-out ISC, 5,000 participant-label permutations and maximum absolute component control (Chen et al., 2016).

Separate and pooled RCA were compared using three repeats of stratified sixfold cross-validation. Both models were fitted within each training fold. Separate components were aligned to the pooled training solution, and each held-out participant was evaluated against the same-label training mean. The outcome was the participant-paired difference in held-out Fisher-z ISC, calculated as separate minus pooled and averaged across RC1 to RC3.

The one-sided test targeted an advantage of separate fitting and used 999 group-label permutations, with both models refitted after every shuffle. A group-stratified paired bootstrap with 5,000 resamples provided the confidence interval. Maximum-statistic correction controlled the component-specific tests. This procedure tested whether separate fitting improved held-out ISC during poetry listening.

### 2.12 Simulation analysis of separate and pooled RCA

Given the substantial neurophysiological heterogeneity associated with ASD, pooled component estimation may preferentially recover spatial patterns that are shared across groups while attenuating group-specific organization. We therefore used simulations to determine how differences in the underlying spatial patterns influence recovery by separate versus pooled RCA. Specifically, we tested the conditions under which group-specific estimation provides more faithful recovery of population-specific reliable components.

We simulated two-group EEG datasets with 64 channels, 1,500 time points, and three stimulus-locked autoregressive sources. RCA was implemented following established formulations that maximize between-participant covariance relative to within-participant covariance (Dmochowski et al., 2015, 2012; Parra et al., 2018). Participant-specific source gains, Gaussian sensor noise, and weak participant-specific activity introduced between-participant variability.

We generated smooth, mean-centred, and mutually orthogonal sensor patterns for the first group. For each corresponding pattern in the second group, we set

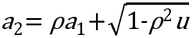

where *u* was orthogonal to *a*_1_. This construction produced the prespecified cross-group pattern correlation (*ρ*). In the shared condition, all three generating patterns were identical across groups (ρ =1.0). In the mixed condition, the first pattern was shared (ρ =1.0), whereas the second and third patterns were differentiated (*ρ* =0.2). In the distinct condition, all three corresponding patterns had correlations of 0.2. We prespecified 0.2 as a low-similarity setting that retained partial overlap between groups. It was a simulation parameter, not an empirical or biological threshold.

For each condition, we simulated groups of 10, 20, 30 or 50 participants and generated 200 independent datasets per group size. Pattern-recovery estimates were based on 200 independent datasets per condition. False-positive rate and power of the refitted permutation procedure were evaluated separately using 300 independently generated datasets per scenario; each inferential dataset was tested with 499 participant-label permutations, with both separate and pooled RCA solutions refitted after every label shuffle. RCA was fitted separately to each group and to the combined sample using ridge regularization of 10^-5^. Estimated patterns were matched to their generating patterns by maximizing the total absolute Pearson correlation under one-to-one Hungarian assignment (Kuhn, 1955). Absolute correlations were used because component polarity is arbitrary. Separate-model recovery was averaged across the patterns recovered within the two groups. Pooled-model recovery was calculated by matching the pooled solution to each group’s generating patterns and averaging across groups.

Sensitivity analyses varied the correlation assigned to differentiated patterns from 0.2 to 0.8 (Morris et al., 2019). We also varied the sensor-noise standard deviation from 0.5 to 2.0, compared group sizes of 20/20, 15/25 and 10/30, and removed 0%, 5%, 10% or 20% of channels. Missing channels were selected independently for each participant and reconstructed by inverse-distance weighting from the four nearest available simulated sensors.

### 2.13 Clinical association analysis

Within the ASD group, spearman correlations assessed associations between clinical measures and participant-level ISC for RC1–RC3 or a descriptive reliability-rank slope, defined as the regression slope of each participant’s ISC across component rank. Clinical measures included available ADOS-2, CARS, ABC, and SRS scores. Analyses used complete cases and were not performed when fewer than eight participants had valid neural and clinical data. Percentile 95% confidence intervals were estimated using 10,000 participant-level bootstrap resamples, and multiple comparisons were controlled using the Benjamini-Hochberg procedure. As a supplementary analysis, we also evaluated whether cartoon-derived neural features discriminated the sampled ASD and TD groups using participant-level internal cross-validation (Supplementary Methods).

## 3 Results

### 3.1 Cartoon viewing shows lower ISC in pooled RCA space

In the pooled RCA space, TD participants showed higher ISC than ASD participants at RC1 (ASD = 0.0202, TD = 0.0525, *p* = .0004) and RC2 (ASD = 0.00347, TD = 0.0237, *p* = .0345), whereas RC3 did not survive correction (*p* = .1639; Table 2; Fig. 1). The same pattern was obtained after linear interpolation. Mean ISC across the 64 sensors was also higher in TD participants before RCA (ASD = 0.00517, TD = 0.0203, *p* = .0001), demonstrating that the group difference was present even without group-specific spatial filtering.

**Table 2.**
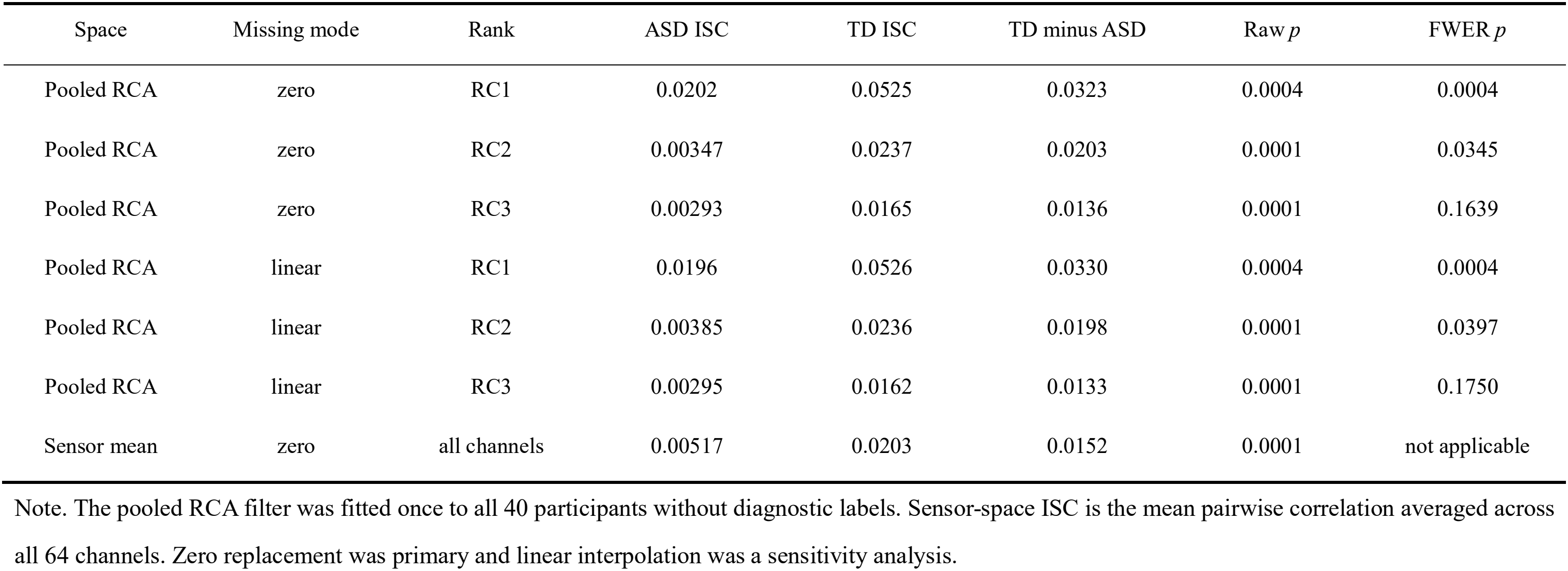
Label-blind pooled common-space and sensor-space ISC during cartoon viewing.

**Fig. 1.**
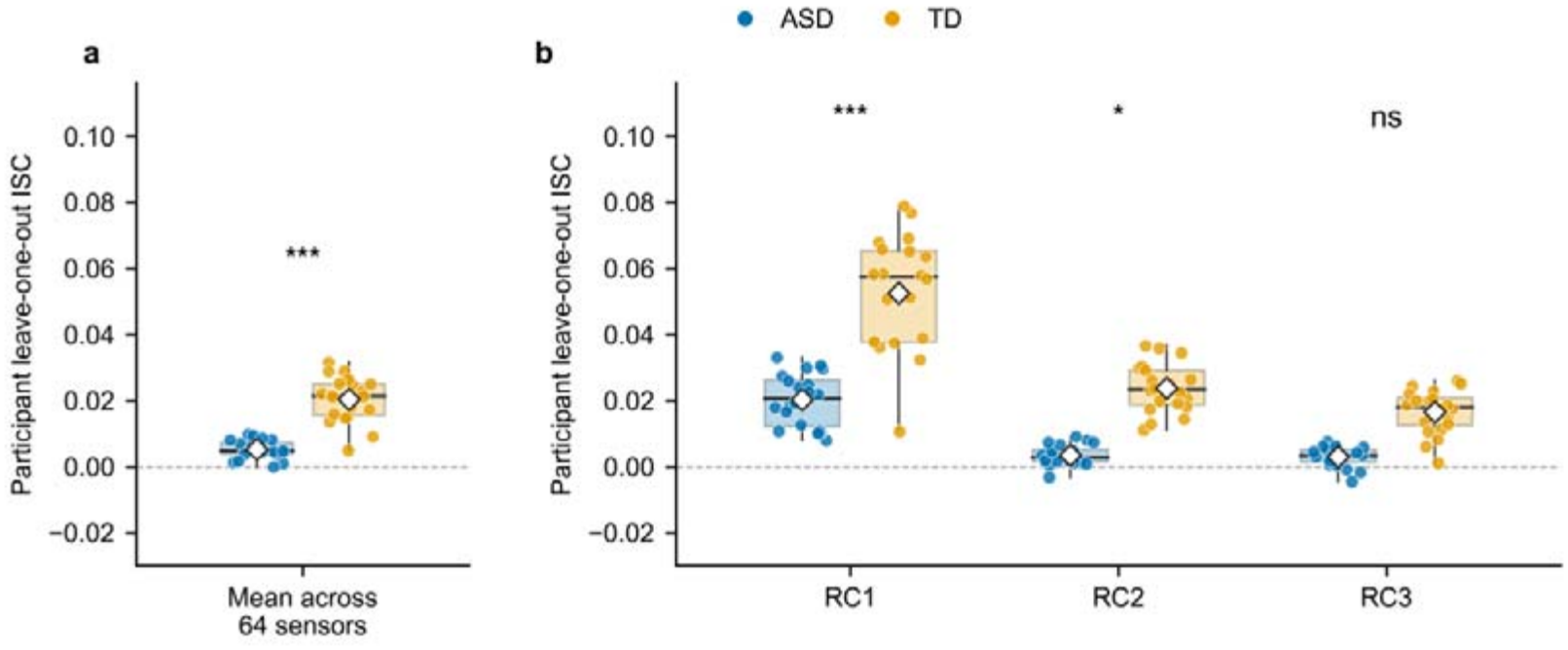
Lower ISC in ASD before and after projection into a pooled common RCA space. (a) Participant leave-one-out ISC averaged across 64 sensors. (b) Partici leave-one-out ISC for RC1–RC3 after fitting one RCA solution to all participants without diagnostic labels. Points represent participants (n = 20 per group), boxes s interquartile ranges and medians, and white diamonds show means. \*\*\**p* < .001, \**p* < .05; ns, *p* > = .05.

**Fig. 2.**
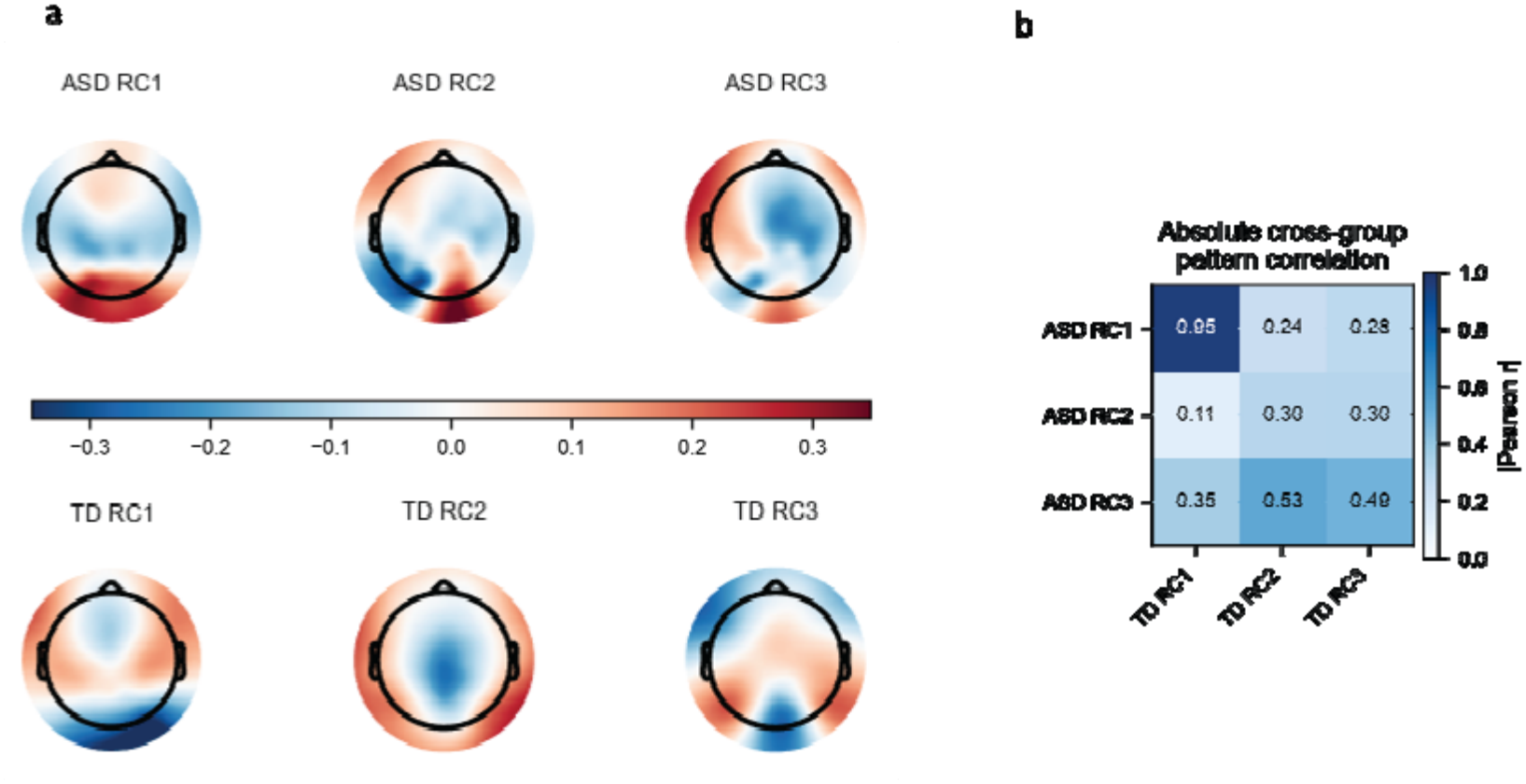
The spatial organization across separately fitted RCA solutions. (a), RC components obtained by covariance transformation of the spatial filters estimated separ from cartoon-viewing EEG in the autism spectrum disorder (ASD; top) and typically developing (TD; bottom) groups. All scalp maps use the same colour scale, as compo polarity is arbitrary, the contour instead of color are readable. (b), Absolute Pearson correlations between ASD-derived and TD-derived activation patterns. ASD RC1 and RC1 showed strong correspondence (|*r*| = 0.95).

### 3.2 Group-specific RCA fits localize the most stable rank-specific difference to RC1

When RCA was fitted separately within each group, phase-randomization tests supported ASD RC1 but not ASD RC2 or RC3, whereas TD RC1–RC3 were reliable (**Er Reference source not found.**a; Table 3). The leading full-sample activation patterns were strongly aligned across groups (|*r*| = .945; **Error! Reference source not foun** whereas correspondence was lower for RC2 (|*r*| = .483) and RC3 (|*r*| = .416). Within-group bootstrap stability was also higher for TD RC1 than ASD RC1 (Supplemen Table 2).

**Table 3.**
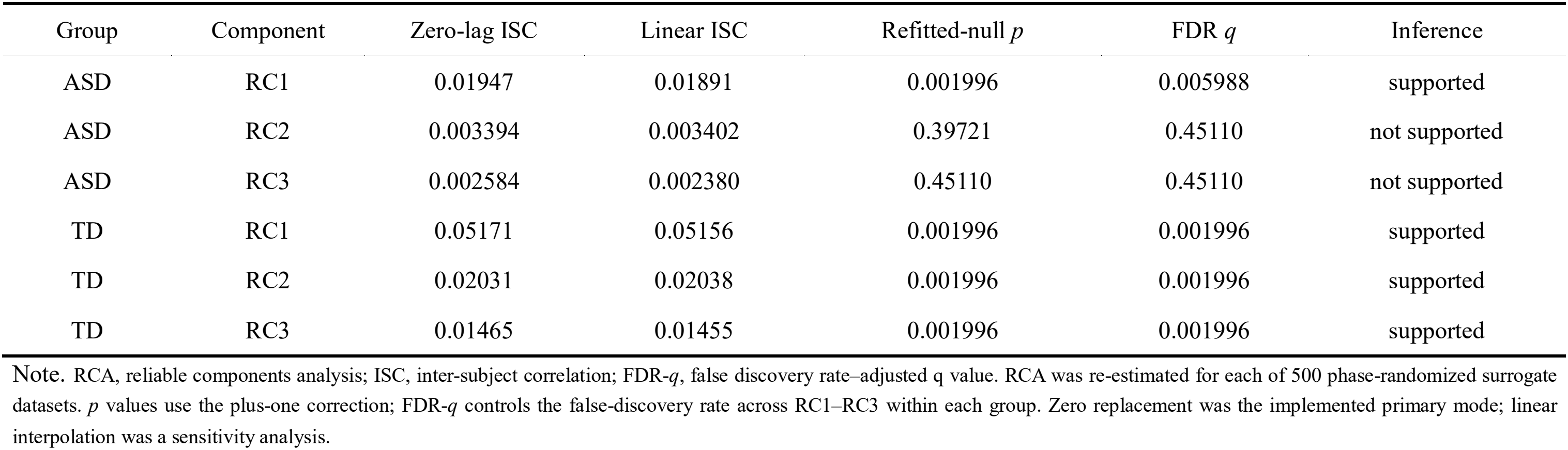
Re-optimized phase-randomization tests and missing-data sensitivity for cartoon RCA.

The direct reliability-spectrum test for separately fitted solutions showed higher TD reliability at all three RCs. The difference survived family-wise correction at RC1 ( = 0.0225, TD = 0.0544, *p* = .001), but not RC2 (*p* = .071) or RC3 (*p* = .227; Table 4). The filter-origin by projected-group interaction was not significant at any matched after correction (RC1 *p* = .120, RC2 *p* = .897, RC3 *p* = .371; Table 5).

**Table 4.**
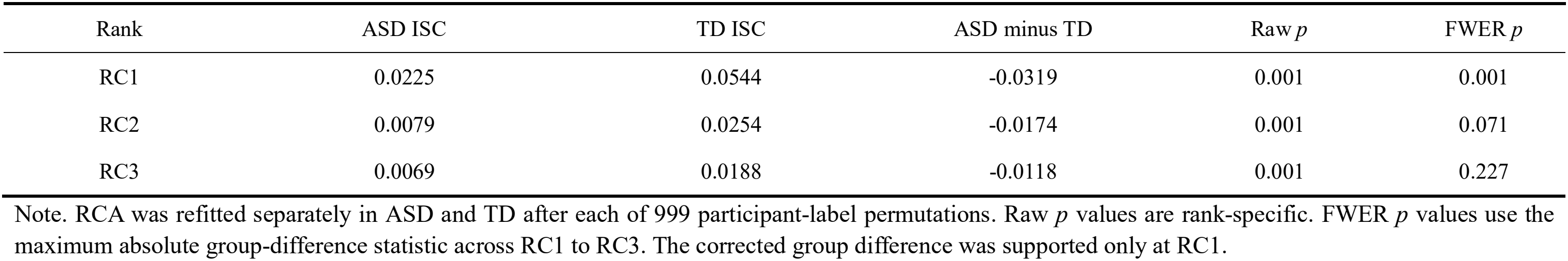
Direct refitted permutation test of the cartoon reliability spectrum.

| Rank | ASD ISC | TD ISC | ASD minus TD | Raw *p* | FWER *p* |
|---|---|---|---|---|---|
| RC1 | 0.0225 | 0.0544 | -0.0319 | 0.001 | 0.001 |
| RC2 | 0.0079 | 0.0254 | -0.0174 | 0.001 | 0.071 |
| RC3 | 0.0069 | 0.0188 | -0.0118 | 0.001 | 0.227 |

Note. RCA was refitted separately in ASD and TD after each of 999 participant-label permutations. Raw *p* values are rank-specific. FWER *p* values use the maximum absolute group-difference statistic across RC1 to RC3. The corrected group difference was supported only at RC1.

**Table 5.**
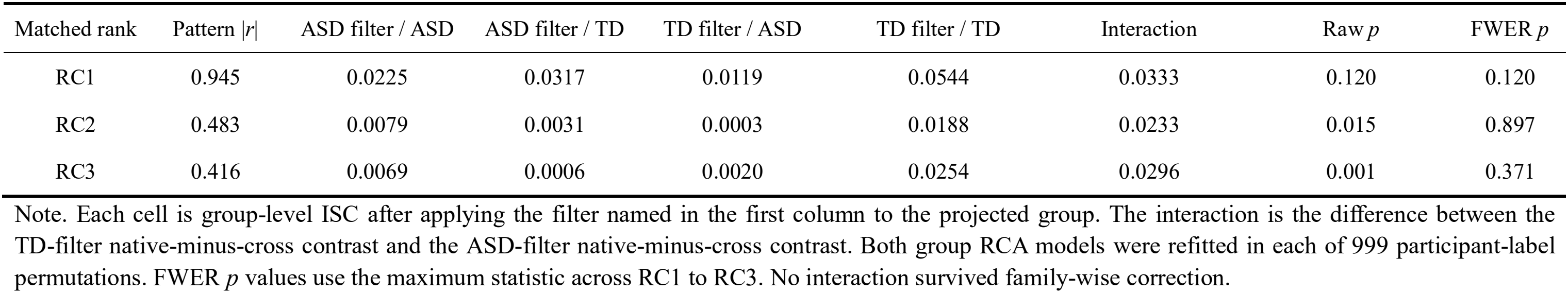
Refitted filter-origin by projected-group interaction during cartoon viewing.

Thus, the results indicate the overlap in the dominant RC1, whereas correspondence at higher component ranks remains dependently across groups.

### 3.3 Children with ASD show lower synchrony and greater response dispersion during cartoon viewing at group-specific RCs

ISC in the separately optimized solutions was lower in ASD at RC1-RC3 (p < .001; Fig. 3; Supplementary Table 3). The ASD-minus-TD difference remained negative u zero replacement and linear interpolation and across start, centre, and end segments retaining 75% or 50% of the data (Supplementary Table 4).

**Fig. 3.**
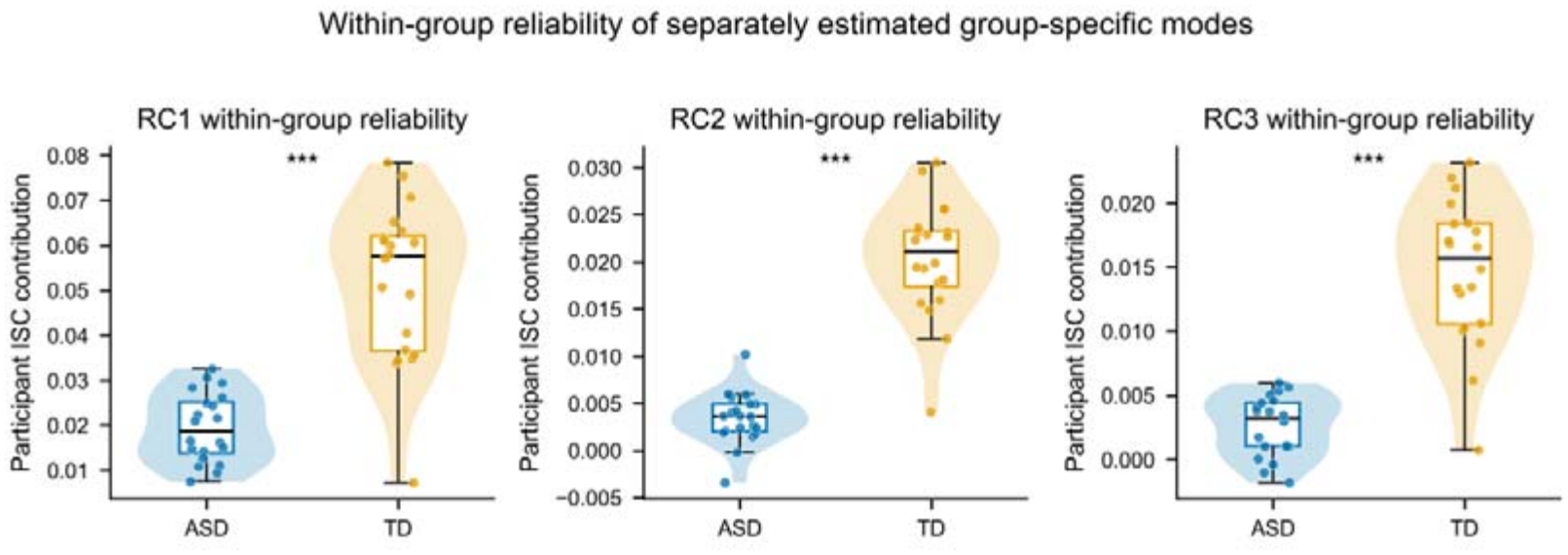
Participant-level ISC is lower in ASD across separately estimated RCA ranks. Participant-level ISC during cartoon viewing is shown for RC1–RC3 in the separ fitted ASD and TD solutions. Each point represents one participant’s mean Pearson correlation with every other participant in the same group. Violin plots show the estim distributions; boxes indicate the interquartile range, and centre lines mark the median. Panel annotations report two-sided Mann–Whitney U tests ( ***p < .001, fdr correc across RC1–RC3.

Time-resolved ISC was assessed in overlapping 1-s windows advanced in 0.2-s steps. Cluster-based permutation tests identified distributed intervals with greater ISC in than ASD (*p* < .05; Fig. 4; Table 6). No corrected interval showed greater ISC in ASD.

**Fig. 4.**
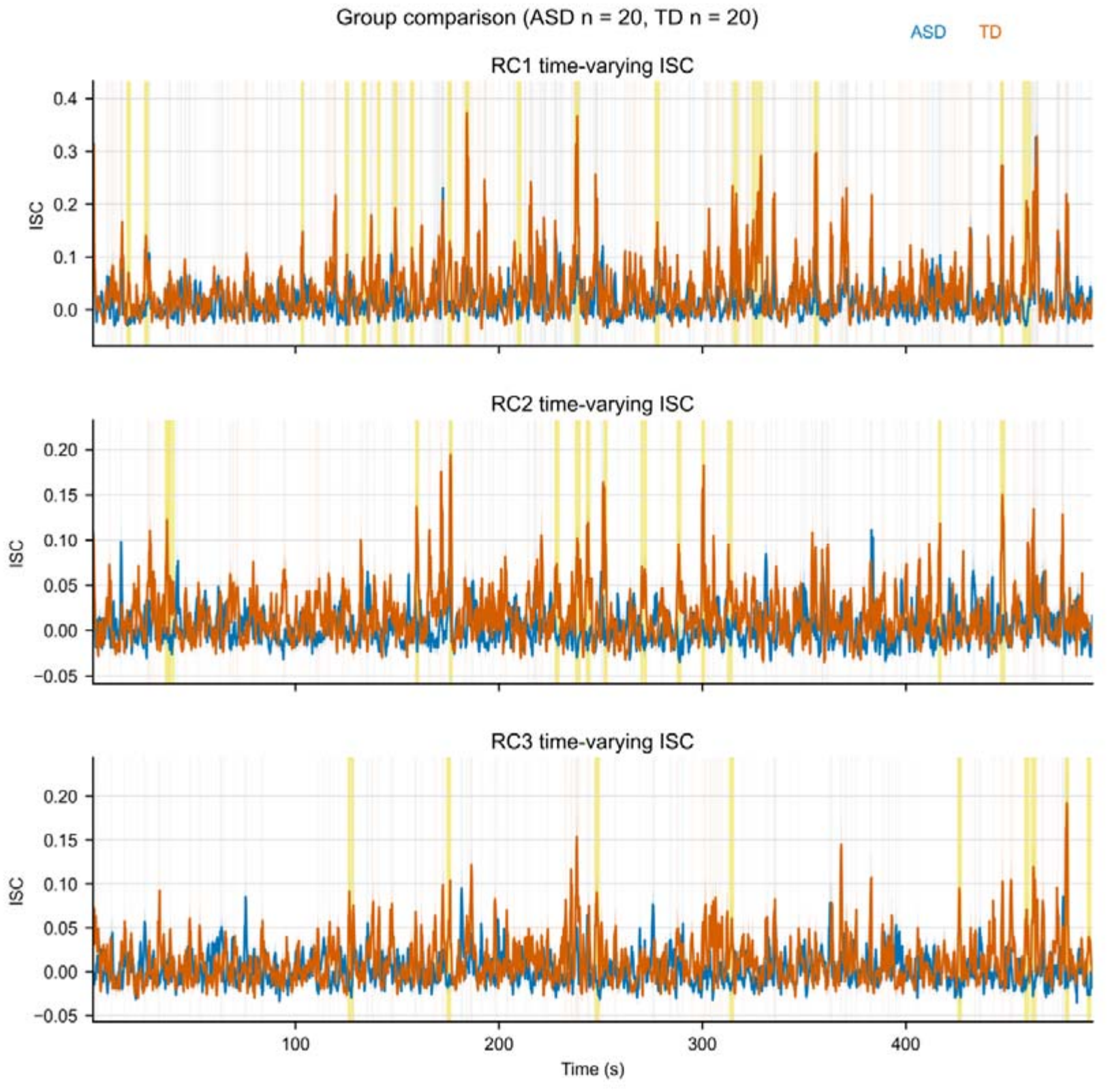
Time-resolved within-group ISC during cartoon viewing. ASD and TD series use the same 500-s interval and identical prespecified inclusion and artifact-rejec criteria. Lines show mean ISC for the separately estimated ASD (blue) and TD (orange) solutions , and shaded bands show ±1 SEM. Yellow bars mark intervals sho greater TD than ASD ISC in two-sided cluster-based permutation tests ( *p* < .05). No interval showed greater ISC in ASD than TD.

**Table 6.** Temporal clusters with greater ISC in the TD solution than in the ASD solution.

| Component | Number of clusters | Cluster-level *p* |
|---|---|---|
| RC1 | 18 | <0.001 |
| RC2 | 13 | <0.001 |
| RC3 | 9 | <0.001 |

Note. ISC, inter-subject correlation; FWE, family-wise error rate. Both groups were analyzed over the same shortest common 492.21-s interval after identical prespecified inclusion and artifact-rejection criteria. Pointwise group contrasts used a cluster-forming threshold of *p* < 0.05. Cluster significance was assessed using the maximum absolute cluster-mass distribution from 1,000 participant-label permutations. Reported clusters survived two-sided cluster-level FWE correction at *p* < 0.05. No cluster showed greater ISC in ASD than TD. Time clusters compare separately optimized reliability ranks.

Participant-pair dispersion was greater in ASD for the concatenated component representation and each component (10,000 label permutations, all *p* < .001; Fig. 5).

**Fig. 5.**
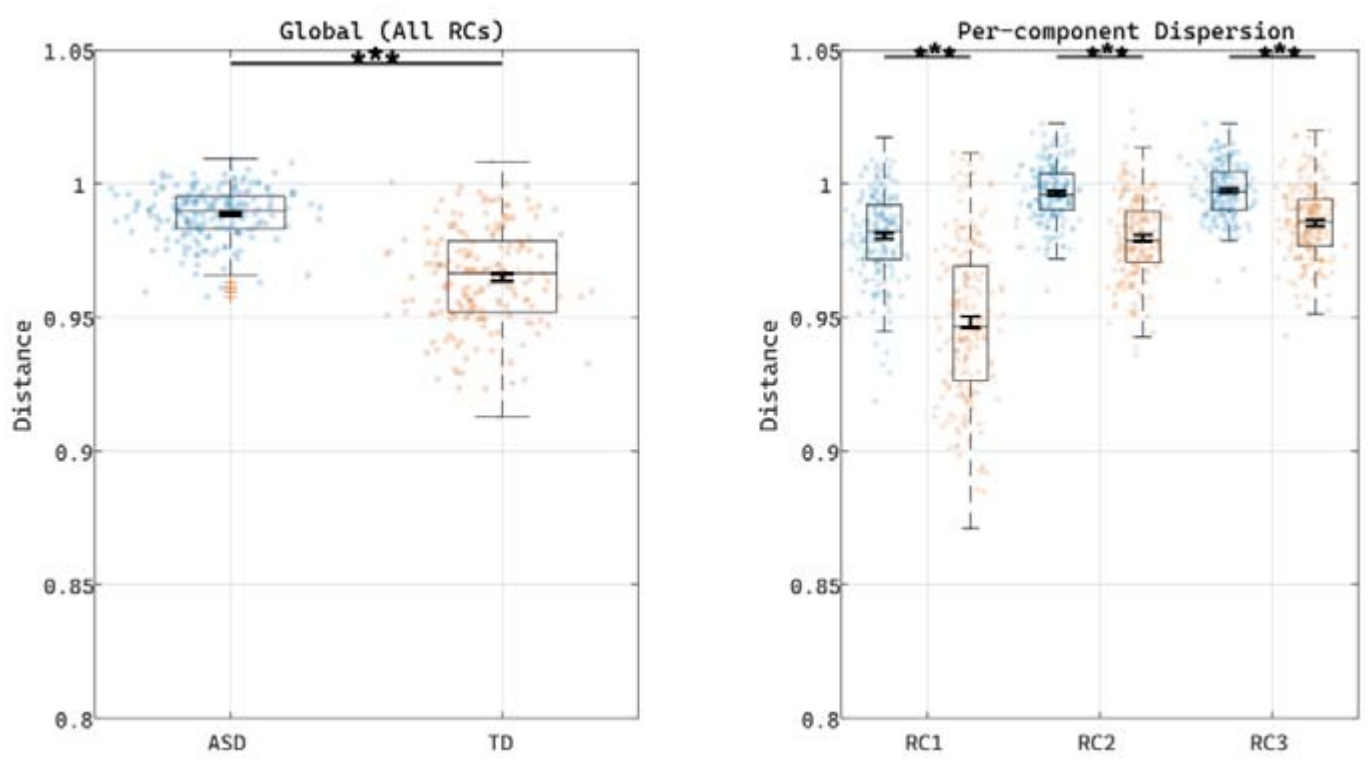
Participant trajectories are more dispersed in ASD during cartoon viewing. Within-group dispersion was quantified as pairwise correlation distance (1-Pearson’s r) between reconstructed participant trajectories in the separately fitted ASD and TD solutions. Left panel: global distance after concatenating the RC1 to RC3 time series for each participant. Right panel: distances calculated separately for RC1, RC2 and RC3 (blue: ASD, orange: TD). Points represent participant-pair distances (190 pairs per group) and are shown for visualization; they were not treated as independent inferential units. Between-group inference used 10,000 participant-label permutations, with group labels shuffled at the participant level to preserve the dependence among pairs sharing a participant. Boxes indicate the interquartile range, and centre lines mark the median. \*\*\**p* < .001.

Together, these analyses show that reduced neural synchrony, was accompanied by greater between-participant variation during the same stimulus, can coexist substantial overlap in the dominant spatial response pattern

### 3.4 Stimulus features identify the contexts of ISC differences

Motion energy was enriched during RC1 intervals in which TD ISC exceeded ASD ISC (*p* = .0209; Fig. 6; Table 7). RC2 and RC3 showed heterogeneous acoustic, linguistic, visual, and saliency profiles, but no additional feature survived both corrections (Supplementary Fig. 1; Supplementary Tables 5 to 7). Measured features did not predict ISC reliably in held-out time segments. Conventional models performed below the training-mean baseline in both groups and every component (Fig. 7; Table 8). Temporal models produced modest positive prediction only for TD RC1, with little or negative performance elsewhere (Table 9).

**Fig. 6.**
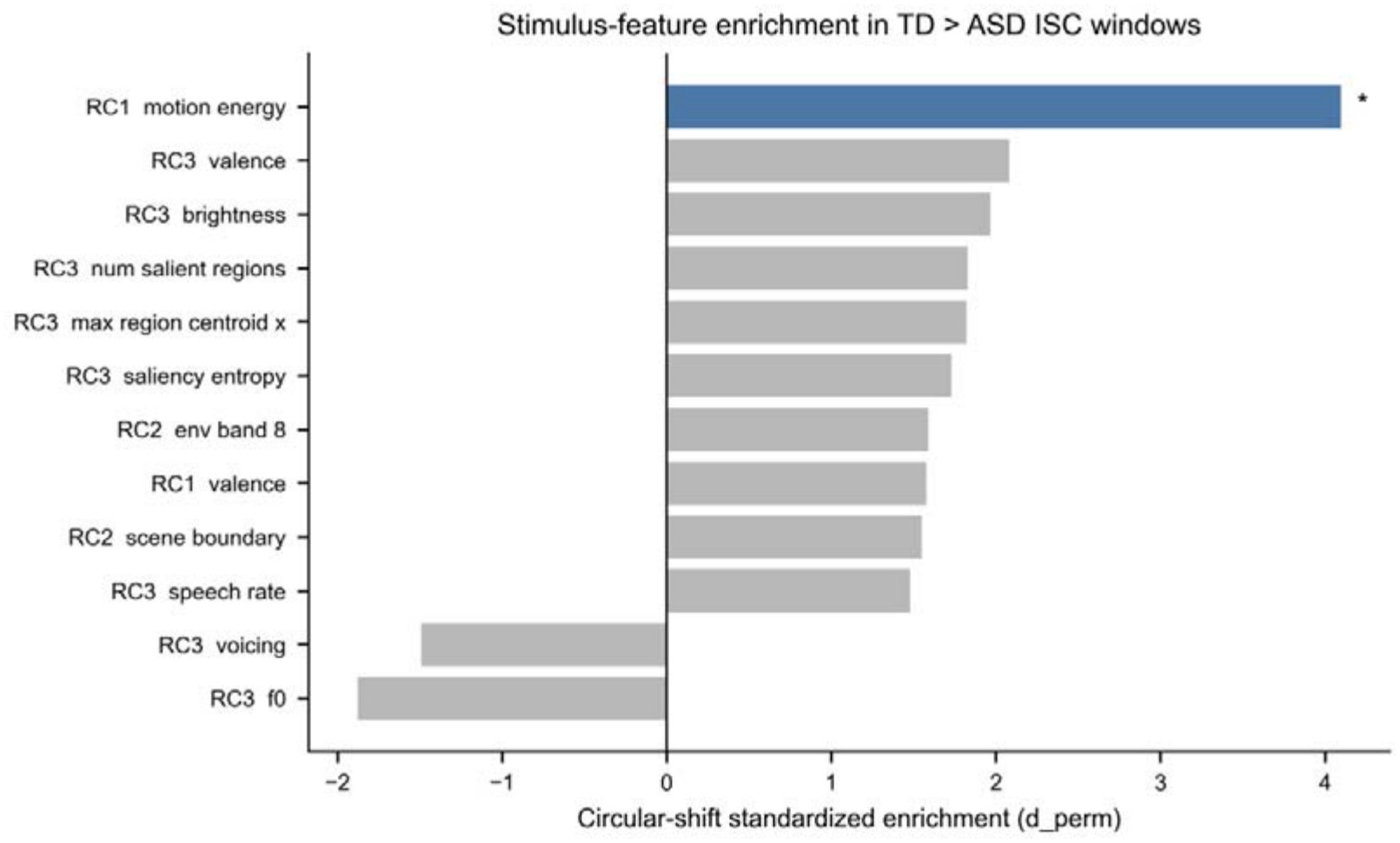
Autocorrelation-aware stimulus-feature enrichment within intervals showing greater TD than ASD ISC. Bars show observed enrichment standardized by 10 circular-shift null values (*d*′_perm_). Joint shifts preserved temporal autocorrelation and cross-feature covariance. \**p* < .05.

**Fig. 7.**
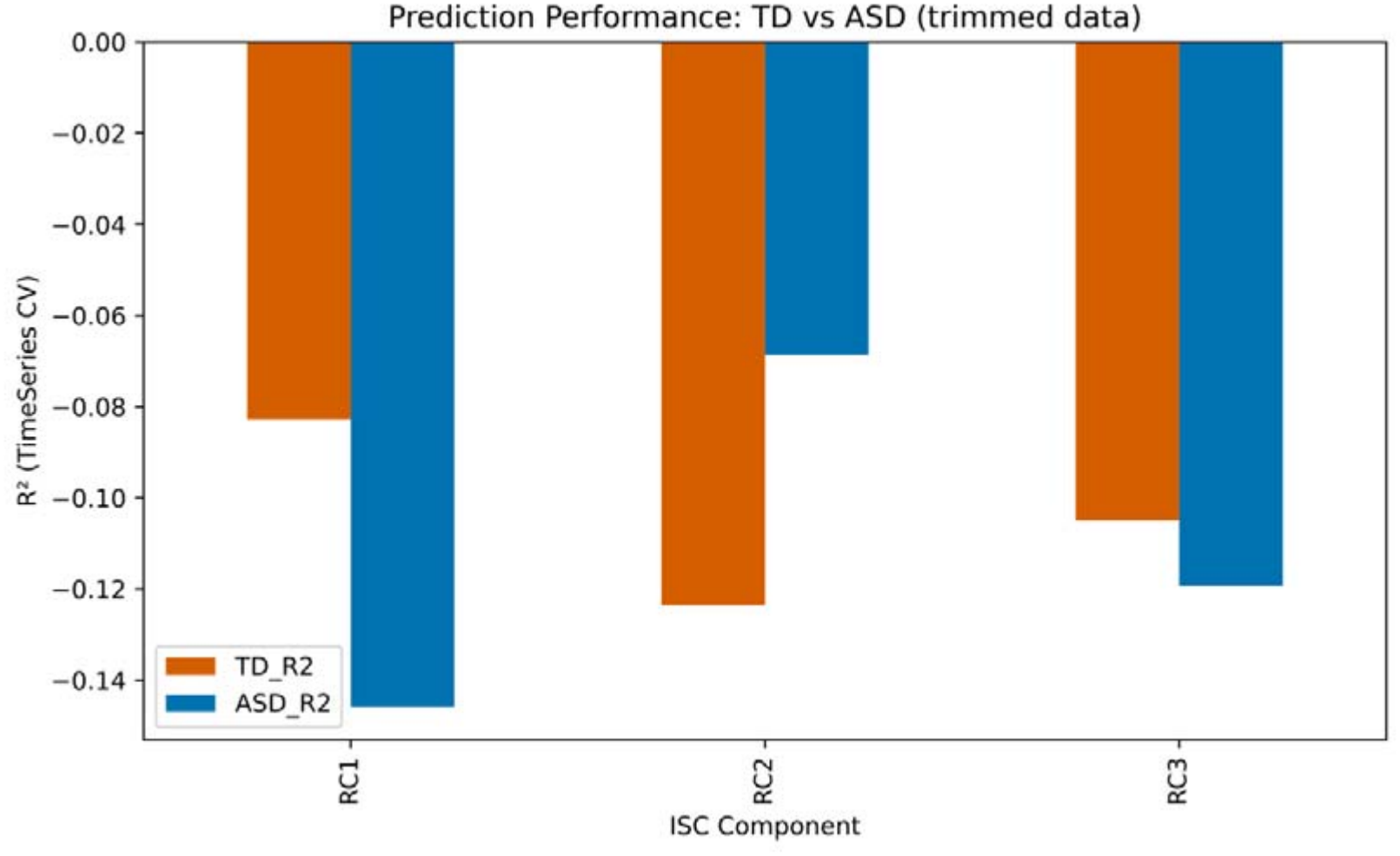
Cross-validated prediction of ISC from synchronous audiovisual descriptors. Bars show mean time-series cross-validated *R*² for the best-performing conventional model reported for each group and RC after aligning the analysed interval. Negative *R*² indicates performance below a baseline that predicts the training-fold mean. All EEG data were trimmed to the same duration.

**Table 7.** Autocorrelation-aware enrichment of stimulus features within intervals showing greater TD than ASD ISC.

| Component | Feature | Testable | Mean standardized enrichment | Number of windows | *d′* <sub>perm</sub> | Circular-shift *p* | FDR *q* (global) | max-T FWER *p* |
|---|---|---|---|---|---|---|---|---|
| RC1 | Motion energy | True | 0.602196 | 168 | 4.09623 | 0.0001 | 0.011699 | 0.020898 |
| RC3 | Valence | True | 0.632895 | 82 | 2.08203 | 0.050895 | 0.948147 | 0.908809 |
| RC3 | Brightness | True | 0.71523 | 82 | 1.967445 | 0.031097 | 0.948147 | 0.960504 |
| RC3 | Fundamental frequency (F0) | True | -0.296242 | 82 | -1.877638 | 0.049895 | 0.948147 | 0.972903 |
| RC3 | Number of salient regions | True | 0.504632 | 82 | 1.82833 | 0.053195 | 0.948147 | 0.983402 |
| RC3 | Maximum salient-region centroid (x-coordinate) | True | 0.49368 | 82 | 1.821447 | 0.067893 | 0.948147 | 0.983402 |
| RC3 | Saliency entropy | True | 0.483364 | 82 | 1.729423 | 0.059894 | 0.948147 | 0.992801 |
| RC1 | Valence | True | 0.326473 | 168 | 1.578642 | 0.111189 | 0.948147 | 0.9995 |
| RC2 | Environmental sound band 8 | True | 0.181636 | 119 | 1.589569 | 0.10439 | 0.948147 | 0.9995 |
| RC2 | Scene boundary | True | 0.128952 | 119 | 1.549571 | 0.038596 | 0.948147 | 0.9995 |

Note. *d* <sub>perm</sub> is the observed enrichment standardized by the circular-shift null distribution. Circular-shift *p* is the two-sided circular-shift *p* value. FDR-*q* (global) controls the false-discovery rate across the complete testable RC-feature family; max-T FWER *p* is based on the maximum statistic. Only RC1 motion energy passed both FDR-*q* (global) < 0.05 and max-T FWER *p* < 0.05.

**Table 8.**
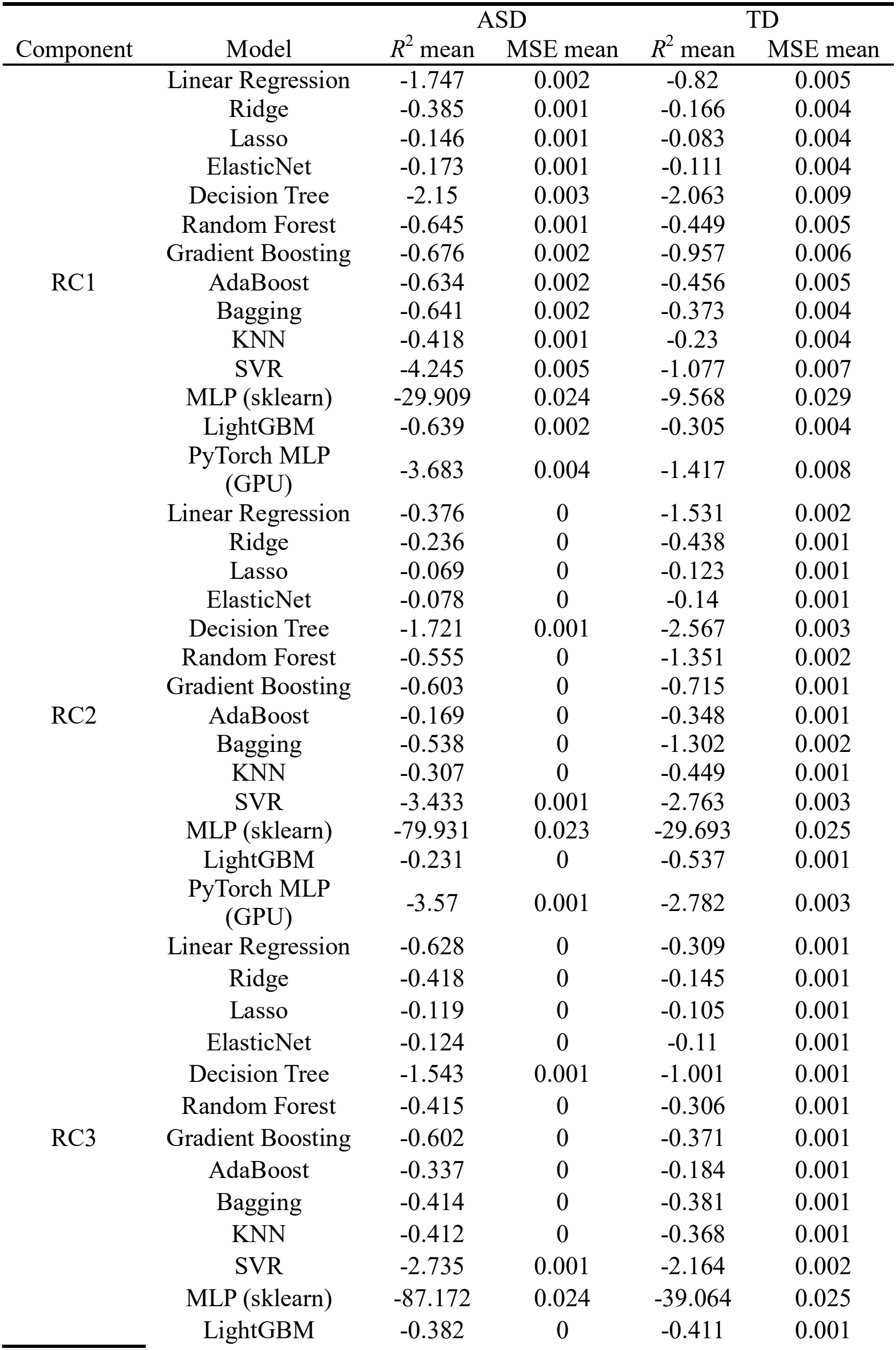
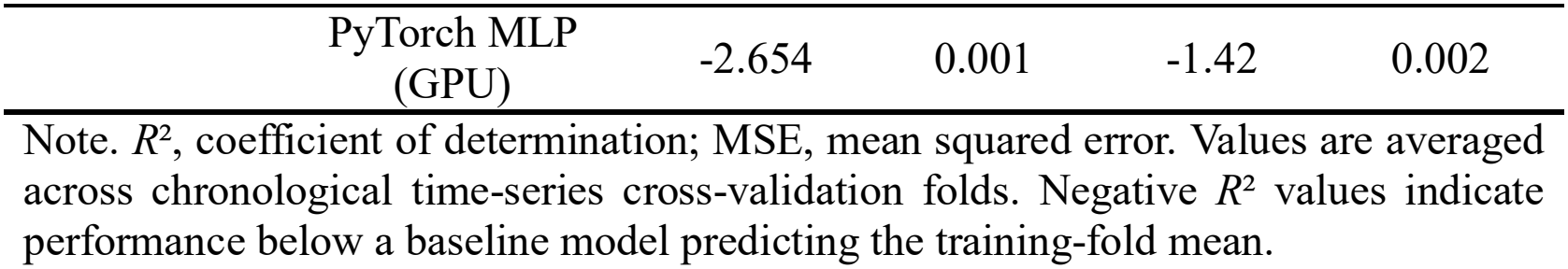
Time-series cross-validated R² and MSE for conventional models predicting ISC from synchronous audiovisual descriptors.

**Table 9.** Held-out R² and MSE for LSTM and TCN models using synchronous and lag-adjusted audiovisual descriptors.

|  | TD |  |  |  |  | ASD |  |  |  |  |
|---|---|---|---|---|---|---|---|---|---|---|
| Component | Model | Sync *R<sup>2</sup>* | Sync MSE | Lag *R<sup>2</sup>* | Lag MSE | Model | Sync *R<sup>2</sup>* | Sync MSE | Lag *R<sup>2</sup>* | Lag MSE |
| RC1 | LSTM | 0.0821 | 0.00375 | 0.0835 | 0.00374 | LSTM | 0.0071 | 0.00194 | –0.0067 | 0.00197 |
|  | TCN | 0.0005 | 0.00408 | 0.0429 | 0.00391 | TCN | –0.0065 | 0.00197 | –0.0115 | 0.00198 |
| RC2 | LSTM | 0.0175 | 0.000948 | –0.0283 | 0.000992 | LSTM | –0.1304 | 0.000427 | –0.1632 | 0.000439 |
|  | TCN | 0.0201 | 0.000946 | –0.0289 | 0.000993 | TCN | –0.1026 | 0.000416 | –0.1550 | 0.000436 |
| RC3 | LSTM | –0.0228 | 0.00112 | –0.0120 | 0.00111 | LSTM | –0.2111 | 0.00032 | –0.1087 | 0.000293 |
|  | TCN | –0.0647 | 0.00116 | –0.0630 | 0.00116 | TCN | –0.2650 | 0.000334 | –0.0566 | 0.000279 |

Note. *R*², coefficient of determination; ISC, inter-subject correlation; MSE, mean squared error; LSTM, long short-term memory network; TCN, temporal convolutional network. Synchronous models use contemporaneous descriptors. Lag-adjusted models used lags selected from the complete series.

### 3.5 Poetry listening reports a specific reliable response

Poetry listening provided a cross-stimulus test of whether the response organization observed during cartoon viewing recurred in an auditory condition in the same cohort. The resulting reliability profile was markedly sparser than during cartoon viewing. Significant within-group reliability was confined to TD RC1 (ISC = 0.0117, p = .0299), whereas the remaining group-specific components did not survive correction. In the pooled space, RC1–RC3 showed no corrected ASD–TD difference (p > .05; Table 10), and no time-resolved contrast survived correction.

**Table 10.** Poetry-listening within-group reliability and pooled-space group comparisons.

| RC | ASD ISC | ASD FWER *p* | TD ISC | TD FWER *p* | TD-ASD Fisher *z* | Pooled FWER *p* |
|---|---|---|---|---|---|---|
| RC1 | -0.004931 | 0.91417 | 0.01165 | 0.02994 | -0.02785 | 0.53369 |
| RC2 | 0.03356 | 0.11178 | 0.000752 | 0.87226 | 0.009163 | 0.96981 |
| RC3 | 0.01813 | 0.40918 | 0.009324 | 0.08982 | 0.02084 | 0.74185 |

Note. n = 18 participants per group; the first poem presentation was primary. Within-group tests used 500 circular-shift permutations with RCA re-estimated each time and maximum-statistic FWER across components. Raw *p* values for ASD RC1-RC3 were 0.61078, 0.03593 and 0.13972; corresponding TD values were 0.02395, 0.31537 and 0.01397. Pooled comparisons used 5,000 label permutations in a label-blind common RCA space and maximum absolute component differences. No time window survived global maximum-statistic correction. Cross-projected primary-repeat ISCs were -0.00818, -0.01029 and -0.00196 for ASD data in the TD space, and -0.00105, 0.00288 and 0.00311 for TD data in the ASD space; no inferential native-versus-cross test was included.

Separate and pooled RCA also yielded comparable held-out performance during poetry listening. The primary separate-minus-pooled difference in Fisher-z ISC was 0.0015 (95% CI, −0.0082 to 0.0116, p = 0.239). Component-level differences were similarly small (RC1 = 0.0033, RC2 = −0.0012, RC3 = 0.0025), with none surviving correction (Supplementary Table 8). Thus, group-specific fitting did not provide a measurable held-out advantage in the poetry condition.

### 3.6 Simulations identify when separate RCA improves spatial-pattern recovery

We used simulations to test whether separate RCA recovered group-specific spatial patterns more accurately when the generating subspaces differed and whether pooling was more efficient under exact sharing. Per group, mean matched absolute recovery for separate RCA was 0.9788, 0.9791 and 0.9777 in the shared, mixed and distinct conditions. Pooled recovery was 0.9807 under exact sharing, 0.8403 in the mixed condition and 0.7583 in the distinct condition. The corresponding separate-minus-pooled differences were -0.0019, 0.1388 and 0.2194 (Fig. 8; Table 11).

**Fig. 8.**
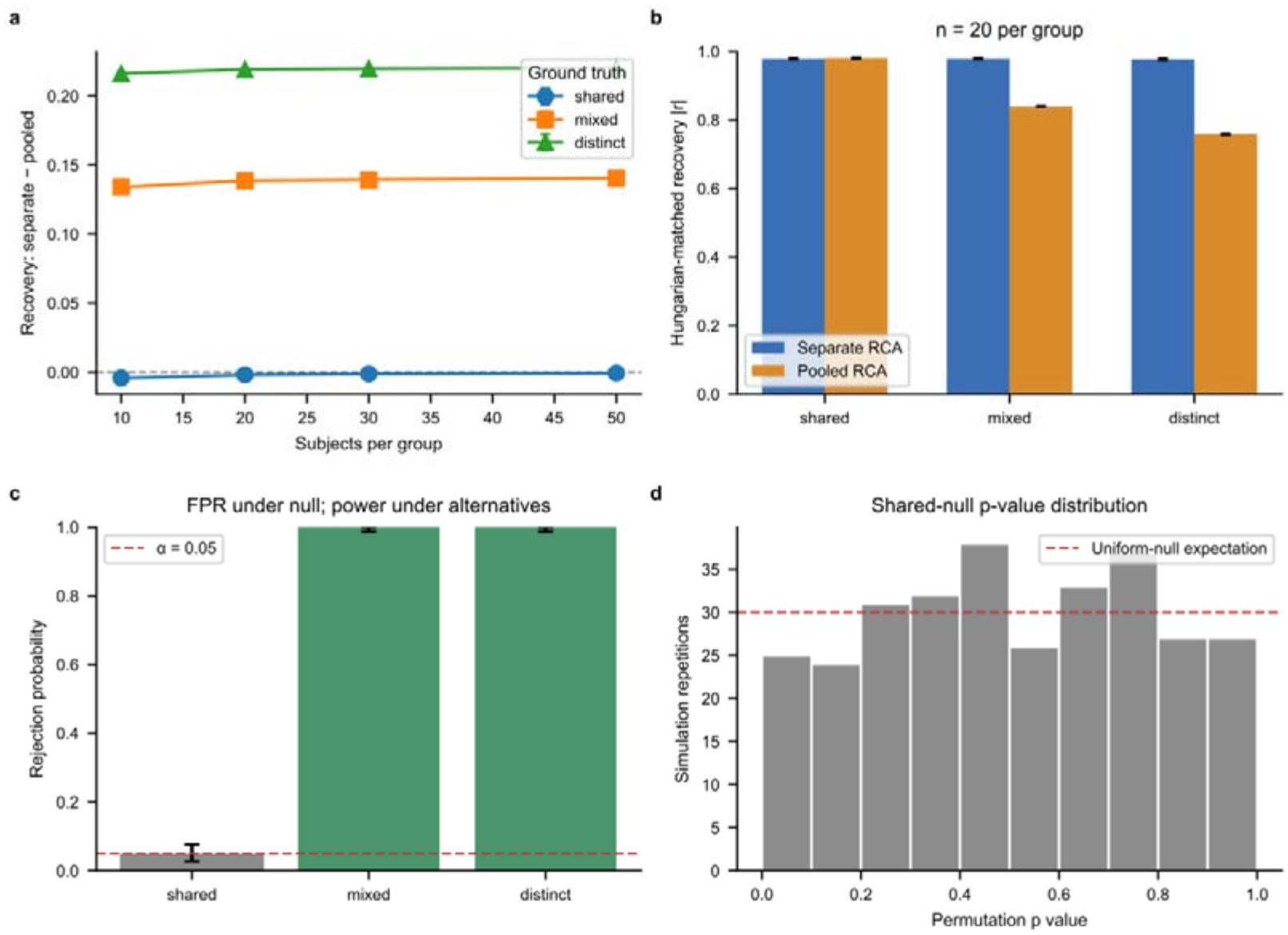
Separate RCA improves spatial-pattern recovery when group patterns differ. (a): Mean difference in recovery accuracy between separate and pooled RCA across group sizes and simulation scenarios. Positive values favour separate RCA. Recovery was quantified as the absolute correlation between estimated and generating patterns after one-to-one Hungarian matching. Each point summarizes 200 independently simulated datasets. (b): Mean recovery accuracy for separate and pooled RCA with 20 participants per group. Error bars show 95% confidence intervals across 200 independently simulated datasets. (c): Rejection probability of the global refitted label-permutation test across 300 independently simulated datasets in each scenario. The shared scenario estimates the false-positive rate under identical group patterns, whereas the mixed and distinct scenarios estimate power under differentiated patterns. Error bars show 95% Wilson confidence intervals, and the horizontal dashed line marks the nominal α level of 0.05. (d): Distribution of plus-one permutation p values across the 300 shared-pattern datasets. The horizontal dashed line shows the expected number of observations per bin under a uniform null distribution. For each test in c and d, 499 label permutations were generated, and both the separate and pooled RCA solutions were refitted after every label shuffle.

**Table 11.**
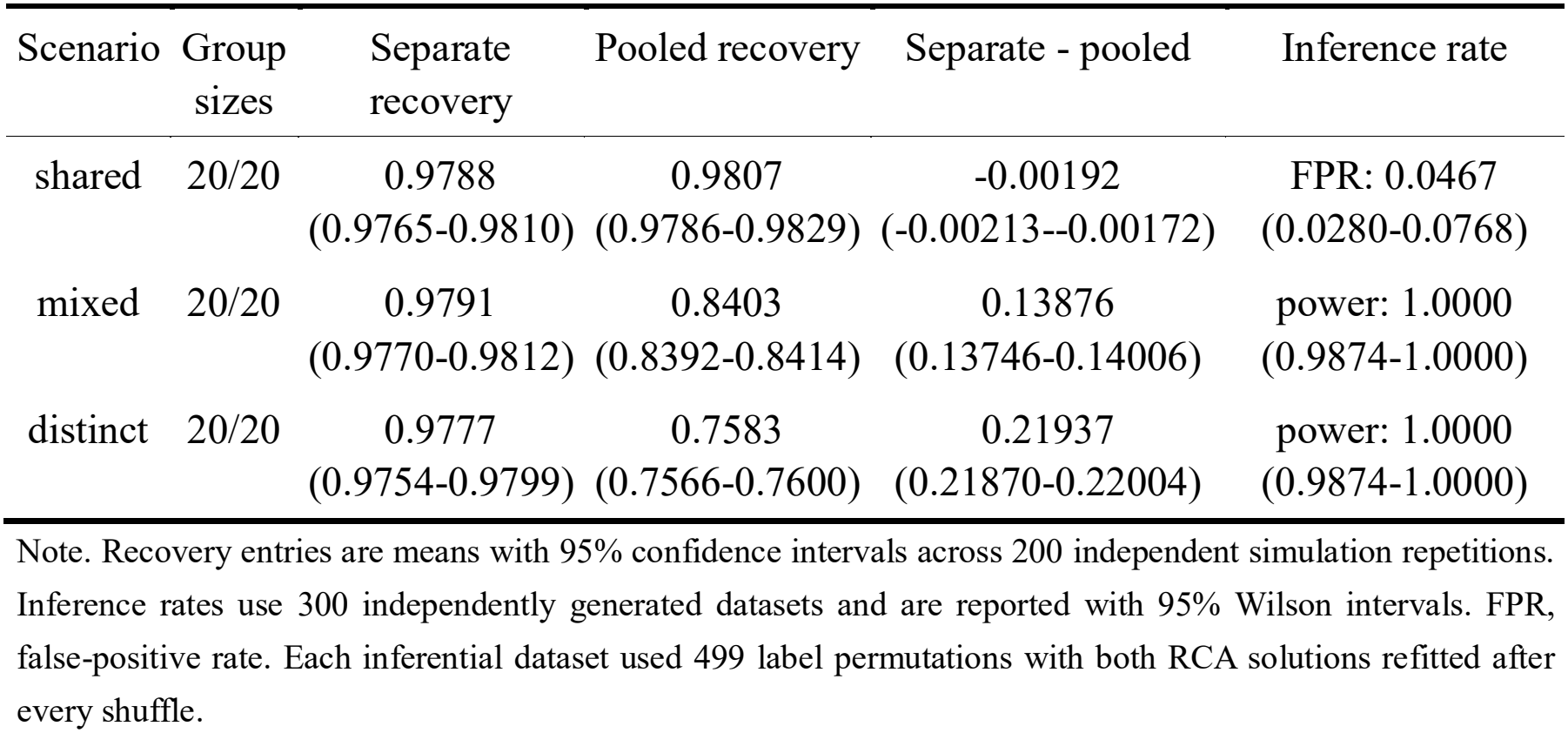
Pattern recovery and label-permutation calibration in the primary simulation benchmark.

The result was consistent across group sizes of 10 to 50 participants (Fig. 8a). Recovery with separate RCA remained stable, while pooled recovery declined as the generating patterns became less similar. Under the exact-sharing null (Fig. 8c, d), the refitted permutation test rejected 14 of 300 datasets. This corresponded to a false-positive rate of 0.0467 (Wilson 95% confidence interval, 0.0280 to 0.0768). Power under the primary alternative was 1.000 (95% confidence interval, 0.9874 to 1.000).

Sensitivity analyses varied pattern correlation from 0.2 to 0.8, noise from 0.5 to 2.0, group sizes from 20/20 to 10/30 and missing channels from 0% to 20%. False-positive rates ranged from 0.0300 to 0.0833. Under combined stress, separate RCA retained a mean recovery advantage of 0.0730, with power of 1.000 and a false-positive rate of 0.0533 (Fig. 9; Table 12).

**Fig. 9.**
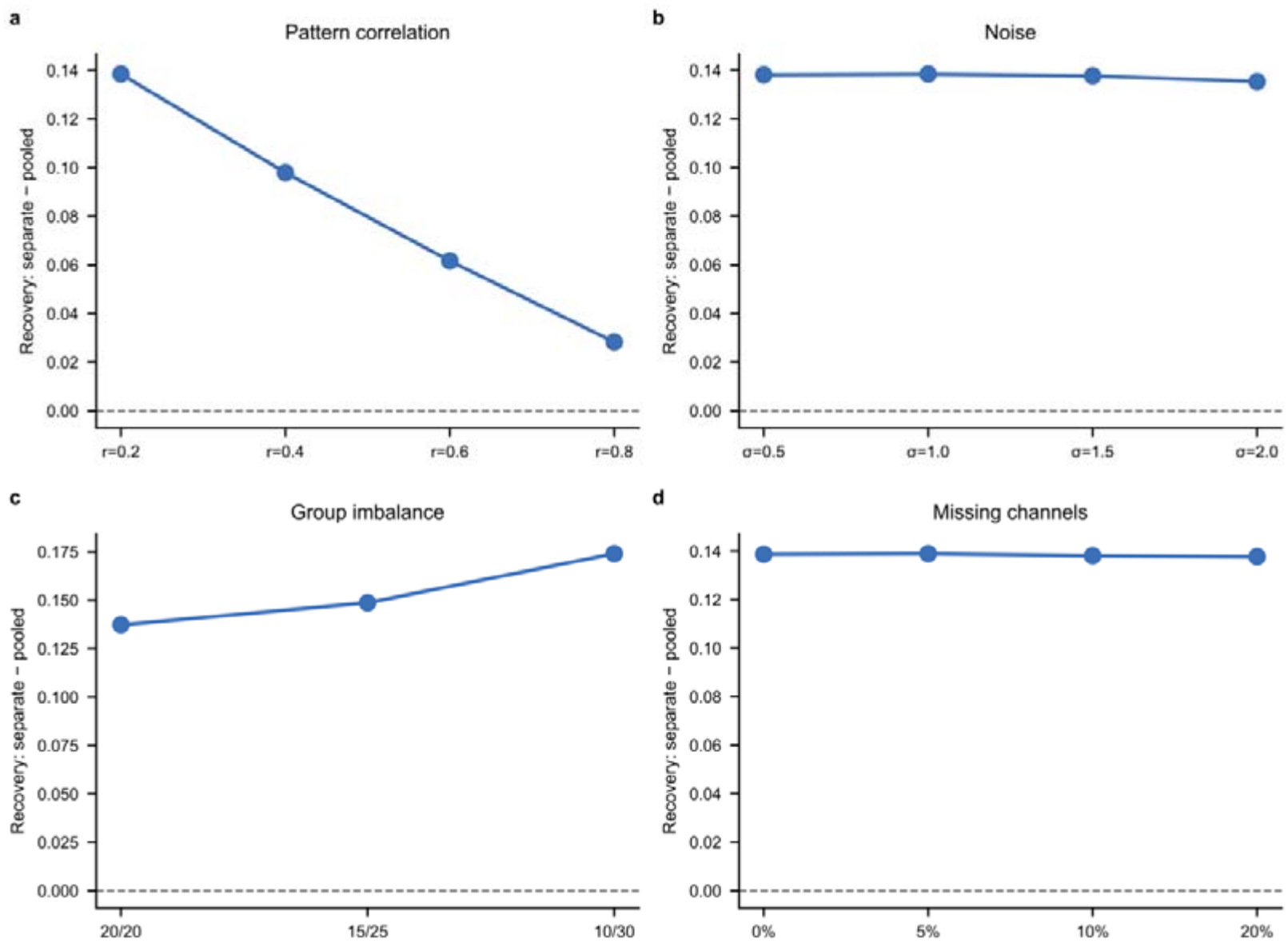
Sensitivity of spatial-pattern recovery and permutation inference. (a-d): Mean separate-minus-pooled difference in pattern-recovery accuracy under the mixed-pattern scenario. RC1 was shared across groups, whereas the cross-group correlations of RC2 and RC3 varied in (a). The remaining panels varied sensor-noise standard deviation (b), group-size imbalance at a fixed total sample size of 40 (c) and the proportion of participant-specific missing channels reconstructed by inverse-distance interpolation (d).

**Table 12.**
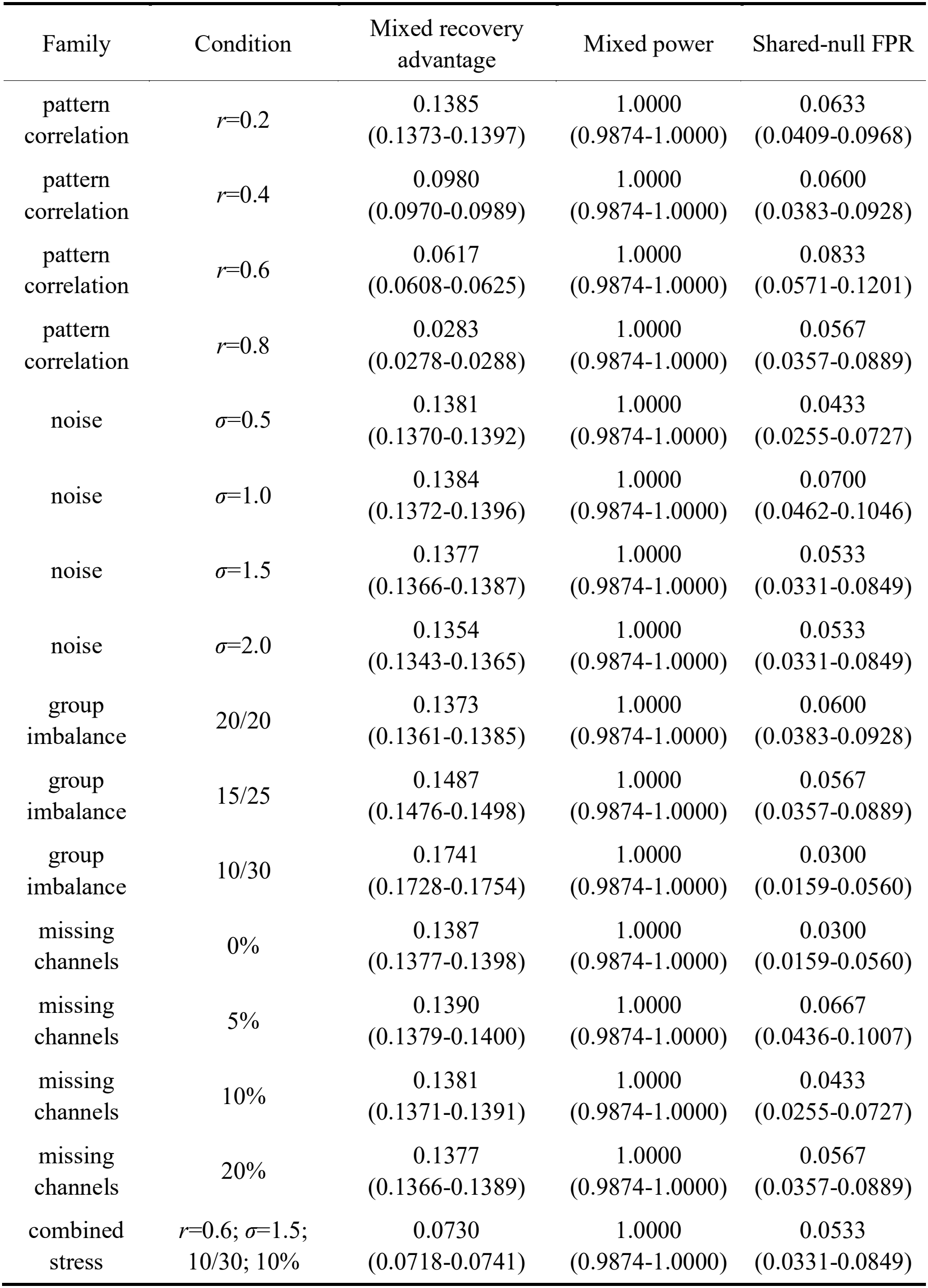
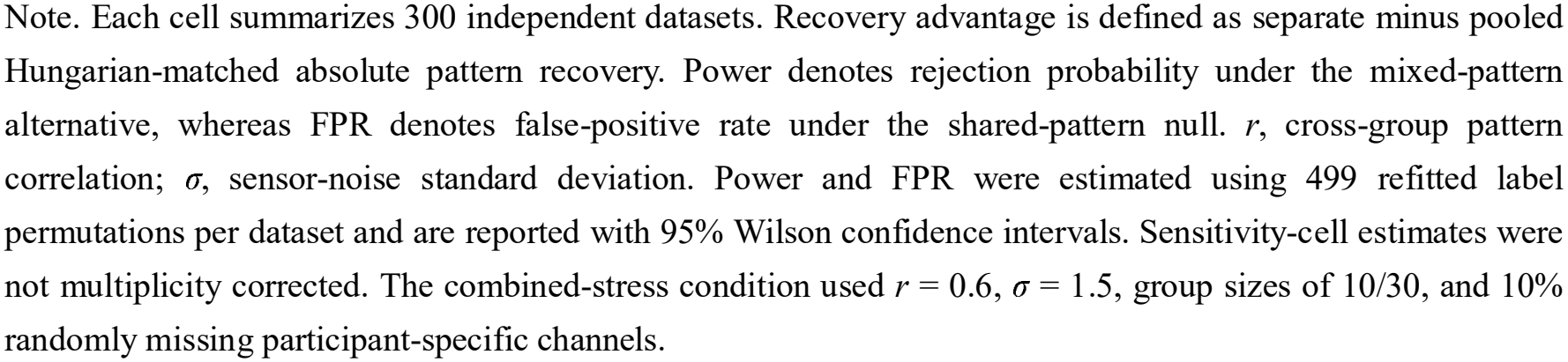
Recovery and inferential sensitivity across pattern correlation, noise, group imbalance and missing channels.

| Family | Condition | Mixed recovery advantage | Mixed power | Shared-null FPR |
|---|---|---|---|---|
| pattern correlation | *r*=0.2 | 0.1385 (0.1373-0.1397) | 1.0000 (0.9874-1.0000) | 0.0633 (0.0409-0.0968) |
| pattern correlation | *r*=0.4 | 0.0980 (0.0970-0.0989) | 1.0000 (0.9874-1.0000) | 0.0600 (0.0383-0.0928) |
| pattern correlation | *r*=0.6 | 0.0617 (0.0608-0.0625) | 1.0000 (0.9874-1.0000) | 0.0833 (0.0571-0.1201) |
| pattern correlation | *r*=0.8 | 0.0283 (0.0278-0.0288) | 1.0000 (0.9874-1.0000) | 0.0567 (0.0357-0.0889) |
| noise | *σ*=0.5 | 0.1381 (0.1370-0.1392) | 1.0000 (0.9874-1.0000) | 0.0433 (0.0255-0.0727) |
| noise | *σ*=1.0 | 0.1384 (0.1372-0.1396) | 1.0000 (0.9874-1.0000) | 0.0700 (0.0462-0.1046) |
| noise | *σ*=1.5 | 0.1377 (0.1366-0.1387) | 1.0000 (0.9874-1.0000) | 0.0533 (0.0331-0.0849) |
| noise | *σ*=2.0 | 0.1354 (0.1343-0.1365) | 1.0000 (0.9874-1.0000) | 0.0533 (0.0331-0.0849) |
| group imbalance | 20/20 | 0.1373 (0.1361-0.1385) | 1.0000 (0.9874-1.0000) | 0.0600 (0.0383-0.0928) |
| group imbalance | 15/25 | 0.1487 (0.1476-0.1498) | 1.0000 (0.9874-1.0000) | 0.0567 (0.0357-0.0889) |
| group imbalance | 10/30 | 0.1741 (0.1728-0.1754) | 1.0000 (0.9874-1.0000) | 0.0300 (0.0159-0.0560) |
| missing channels | 0% | 0.1387 (0.1377-0.1398) | 1.0000 (0.9874-1.0000) | 0.0300 (0.0159-0.0560) |
| missing channels | 5% | 0.1390 (0.1379-0.1400) | 1.0000 (0.9874-1.0000) | 0.0667 (0.0436-0.1007) |
| missing channels | 10% | 0.1381 (0.1371-0.1391) | 1.0000 (0.9874-1.0000) | 0.0433 (0.0255-0.0727) |
| missing channels | 20% | 0.1377 (0.1366-0.1389) | 1.0000 (0.9874-1.0000) | 0.0567 (0.0357-0.0889) |
| combined stress | *r*=0.6; *σ*=1.5; 10/30; 10% | 0.0730 (0.0718-0.0741) | 1.0000 (0.9874-1.0000) | 0.0533 (0.0331-0.0849) |

Note. Each cell summarizes 300 independent datasets. Recovery advantage is defined as separate minus pooled Hungarian-matched absolute pattern recovery. Power denotes rejection probability under the mixed-pattern alternative, whereas FPR denotes false-positive rate under the shared-pattern null. *r*, cross-group pattern correlation; *σ*, sensor-noise standard deviation. Power and FPR were estimated using 499 refitted label permutations per dataset and are reported with 95% Wilson confidence intervals. Sensitivity-cell estimates were not multiplicity corrected. The combined-stress condition used *r* = 0.6, *σ* = 1.5, group sizes of 10/30, and 10% randomly missing participant-specific channels.

Pooled RCA efficiently recovered a common response space when generating patterns were identical, whereas separate RCA increasingly improved recovery as the patterns diverged. These simulations establish estimator behavior under known conditions; the empirical findings above determine which interpretation is better supported by the recorded EEG.

### 3.7 Cartoon-derived neural features separate the sampled groups but show limited clinical association

Internally validated leave-one-participant-out classification yielded a receiver-operating-characteristic area under the curve of 0.905 (95% CI, 0.795–0.985) and an accuracy of 0.825, with TD sensitivity of 0.750 and ASD specificity of 0.900 (Supplementary Table 9). These estimates quantify separation within the present cohort rather than diagnostic performance. No association between neural measures and available clinical scores survived Benjamini–Hochberg correction (Table 13), indicating that group-level separability did not translate into robust correspondence with individual clinical variation.

**Table 13.** Associations between clinical measures and participant-level ISC in the ASD group.

| predictor | Clinical score | Spearman *ρ* | 95% CI | *p* | FDR *q* (global) |
|---|---|---|---|---|---|
| RC1_ISC | ADOS | -0.23634 | [-0.62199, 0.235046] | 0.315767 | 0.622785 |
| RC1_ISC | CARS | 0.232206 | [-0.489451, 0.738208] | 0.445226 | 0.622785 |
| RC1_ISC | ABC | -0.466667 | [-0.725535, 0.153846] | 0.173939 | 0.556604 |
| RC1_ISC | SRS | -0.569069 | [-0.864407, -0.039444] | 0.042382 | 0.170161 |
| RC2_ISC | ADOS | -0.174145 | [-0.629714, 0.350587] | 0.462769 | 0.622785 |
| RC2_ISC | CARS | 0.260183 | [-0.390819, 0.78091] | 0.390612 | 0.622785 |
| RC2_ISC | ABC | -0.151515 | [-0.8625, 0.710692] | 0.676065 | 0.772646 |
| RC2_ISC | SRS | -0.193373 | [-0.754587, 0.572669] | 0.526744 | 0.6483 |
| RC3_ISC | ADOS | 0.23323 | [-0.261925, 0.64479] | 0.322363 | 0.622785 |
| RC3_ISC | CARS | 0.705012 | [0.217919, 0.916835] | 0.007115 | 0.113841 |
| RC3_ISC | ABC | 0.260606 | [-0.610063, 0.898734] | 0.467089 | 0.622785 |
| RC3_ISC | SRS | -0.038675 | [-0.701571, 0.629845] | 0.900177 | 0.960189 |

Note. ρ, Spearman correlation; CI, participant-bootstrap 95% confidence interval. FDR-*q* values were calculated using the Benjamini–Hochberg procedure across all reported clinical tests. No association survived FDR-*q* < 0.05.

## 4 Discussion

“Peppa pig” cartoon viewing study revealed reduced ISC in children with ASD relative to TD children in both pooled and group-specific RCA space. At the same time, the dominant spatial filter pattern, i.e., RC1, was strongly aligned across groups with greater cross-group differentiation in high-rank spatial filter patterns, i.e., RC2-RC3. Together, these findings indicate that reduced neural synchrony in ASD can coexist with a broadly shared dominant spatial response pattern, while differentiation becomes more apparent in component at higher ranks.

### 4.1 Reduced neural synchrony within a shared dominant spatial configuration

Pooled and group-specific RCA provide complementary perspectives on naturalistic neural responses. Whereas pooled RCA identified significant group differences at RC1 and RC2 within a common spatial coordinate system, group-specific RCA estimation localized the significant group difference to RC1, indicating that component-specific differences depend on the spatial estimation framework. Despite reduced RC1 synchrony in ASD, its strong cross-group spatial correspondence and the absence of a significant native-group projection advantage suggest a largely shared dominant spatial response configuration. The occipital-dominant distribution of RC1, together with the enrichment of visual motion energy during intervals of reduced synchrony in ASD, suggests its involvement in visual sensory encoding, dynamic visual processing, and stimulus-driven attention (Cohen and Parra, 2016; Dmochowski et al., 2015, 2012; Ki et al., 2016; Manning et al., 2019). These findings support the shared-pattern hypothesis, whereby common sensory constraints may preserve the dominant spatial response configuration across groups despite reduced temporal convergence in ASD.

### 4.2 Differentiation in the organization of additional reliable response modes

Beyond RC1, significant response reliability extended to RC2 and RC3 in TD children but was absent in ASD children, accompanied by substantially weaker cross-group spatial correspondence at RC2 (|r| = .483) and RC3 (|r| = .416). These findings suggest that group differences extend beyond reduced synchrony within a shared dominant response to the population-level organization of additional reliably recoverable response modes. Whereas dominant responses may be strongly constrained by physical stimulus properties, additional responses may be more sensitive to individual variability in sensory selection, attention, speech processing, audiovisual integration, and narrative interpretation. The contrasting posterior-frontal and centro-parietal configurations of RC2 suggest possible involvements of attentional selection and audiovisual speech processing (Corbetta and Shulman, 2002; Crosse et al., 2015; Eimer, 1996; Lalor and Foxe, 2010; Luck and Hillyard, 1994; Van der Hallen et al., 2015; Wang et al., 2025), while the distributed anterior-posterior configurations of RC3 may relate to contextual integration over extended temporal windows (Cohen et al., 2017; Dmochowski et al., 2012; Hasson et al., 2008; Ki et al., 2016; Lerner et al., 2011).

Rather than indicating the absence of corresponding neural processes, the restricted reliability profile in ASD may reflect greater spatiotemporal heterogeneity across individuals. Neural heterogeneity in ASD may therefore manifest not only as less consistent expression of shared neural responses but also as differences in the extent to which additional responses form reliably recoverable population-level configurations.

### 4.3 Spatial divergence favors group-specific estimation of reliable neural responses

While pooled and group-specific RCA achieved comparable spatial-pattern recovery under shared-pattern conditions, separate estimation increasingly outperformed pooling as spatial divergence increased, suggesting that pooling may obscure group-specific spatial features (Dmochowski et al., 2015). The strong cross-group spatial correspondence of RC1 and weaker correspondence of RC2 and RC3 are consistent with the mixed-pattern simulation, where shared and differentiated spatial organization coexist. These findings highlight the complementary value of pooled and group-specific RCA in distinguishing reduced temporal convergence within shared spatial configurations from potential differences in the organization of additional reliable response modes in ASD.

### 4.4 Temporal heterogeneity of shared neural responses

Children with ASD showed reduced ISC across multiple periods of the cartoon. Given the substantial spatial correspondence of the dominant neural response between groups, reduced neural synchrony in ASD may reflect, at least in part, heterogeneous temporal response pattern (Hasson et al., 2008; Nastase et al., 2019). Such heterogeneity may arise from individual differences in attentional allocation, sensory encoding, speech tracking, and multisensory integration, consistent with evidence of atypical audiovisual temporal coordination and speech encoding in ASD (Crosse et al., 2015; Stevenson et al., 2014; Wang et al., 2025).

Heterogeneity may also emerge at longer timescales through divergent event segmentation, prior expectations and uncertainty, given that neural responses during naturalistic viewing are tightly coupled to event structure (Baldassano et al., 2017; Hasson et al., 2008; Lawson et al., 2017; Lerner et al., 2011; Pellicano and Burr, 2012; Speer et al., 2007; Van de Cruys et al., 2014). Therefore, differences in detecting event boundaries, prioritizing social content, or revising situational models, may lead to desynchronized neural trajectories.

### 4.5 Neural convergence depends on stimulus context

Reduced neural synchrony in children with ASD during cartoon viewing was distributed across multiple intervals, with visual motion energy selectively elevated during intervals in which RC1 synchrony was greater in the TD than in the ASD group. Together with the posterior distribution of RC1, and the enrichment of visual motion energy is consistent with previous studies about visual motion processing (Manning et al., 2019) and global motion processing in ASD (Van der Hallen et al., 2015). Motion-rich periods may impose greater demands on the temporal coordination of visual processing and stimulus-driven attention, thereby providing contexts in which individual differences in neural response consistency become more apparent. This interpretation is consistent with the shared-pattern hypothesis: dynamic visual information may provide common sensory constraints that preserve the dominant spatial response configuration across groups, while heterogeneous processing of meaningful audiovisual and social events may reduce temporal convergence in ASD. Indeed, naturalistic neural synchrony reflects both sensory-specific and supramodal processing (Cohen and Parra, 2016) and is modulated by attention, narrative coherence, and the social and audiovisual structure of stimuli (Cohen et al., 2017; Dmochowski et al., 2012; Jan et al., 2019; Ki et al., 2016; Wang et al., 2025). Thus, visual motion may mark contexts in which group differences in the temporal expression of a shared dominant response become particularly pronounced, rather than being an isolated causal determinant of reduced synchrony in ASD.

### 4.6 Cross-stimulus recurrence of reliable neural response organization

The poetry-listening condition examined whether the organization of reliable neural responses observed during cartoon viewing recurred in a different naturalistic context. Unlike cartoon viewing, significant within-group reliability during poetry listening was observed only in RC1 in TD children. The weaker response reliability in both groups suggests that the emergence of reliable response modes may depend on the sensory and temporal structure of the stimulus. Dynamic audiovisual information during cartoon viewing may provide stronger common sensory constraints on neural responses than auditory poetry alone, facilitating greater inter-subject convergence.

Overall, the poetry findings suggest that the component-dependent organization observed during cartoon viewing may not generalize across naturalistic contexts. Considering the differences in stimulus modality, temporal structure, and overall response reliability, the present results highlight the importance of stimulus context in characterizing the temporal reliability and spatial organization of neural responses in ASD, consistency with a broader view in which neural convergence depends on the interaction between stimulus demands and individual response characteristics (Bolton et al., 2018; Hasson et al., 2009a; Lin et al., 2026; Lyons et al., 2020; Mangnus et al., 2025).

### 4.7 Heterogeneity and individual-level relevance

This study suggests that the neural heterogeneity in ASD may manifest both as reduced temporal consistency within shared spatial configurations and as differences in the organization of additional reliable response mode. Individual variability in attention, sensory encoding, audiovisual integration, and social information processing may contribute to both dimensions (Byrge et al., 2015; Hasson et al., 2009b; Stevenson et al., 2014; Wang et al., 2025).

Importantly, the absence of reliable responses beyond RC1 at the population level may reflect heterogeneous spatiotemporal expression rather than the absence of corresponding neural processes within individuals. Although cartoon-derived neural features substantially differentiated ASD and TD children under internal cross-validation, none of the associations between neural measures and clinical scores (ADOS-2, CARS, ABC, or SRS) remained significant after correction for multiple comparisons. This distinction between group-level separability and individual clinical correspondence suggests that naturalistic neural measures may capture aspects of individual variability in neural processing that are not directly reflected by aggregate clinical symptom scores.

### 4.8 Limitation

Several limitations should be acknowledged. The modest sample size limit the precision and generalizability of the findings. Future studies with larger cohorts, controlled stimulus comparisons, concurrent behavioral measures, and independent validation are needed to establish the robustness, functional significance, and clinical relevance of the observed response organization.

## 5 Conclusion

Children with ASD showed reduced neural synchrony during cartoon viewing accompanied by a component-dependent organization of reliable neural responses. This reduction was observed across in both common and group-specific RCA solutions, while higher-rank response patterns showed greater cross-group differentiation. These findings suggest that neural heterogeneity in ASD may manifest both as reduced temporal consistency within shared spatial response configurations and as differences in the emergence and organization of additional reliable responses. Jointly examining temporal reliability and spatial response organization may therefore provide a more comprehensive framework for understanding naturalistic neural processing in ASD than measures of inter-subject synchrony alone.

## Declaration of generative AI and AI-assisted technologies in the manuscript preparation process

During the preparation of this work the author(s) used DeepSeek, Doubao and OpenAI Codex for language editing. After using this tool/service, the author(s) reviewed and edited the content as needed and take(s) full responsibility for the content of the published article.

## Acknowledgements

The authors thank all participants and their families for their time and contribution. This work was supported by grants to X.W. from the National Natural Science Foundation of China (NSFC 82501851), Project ZR2025QC1407 Supported by Shandong Provincial Natural Science Foundation, and grant to S.Y. (NSFC 82471549).

## Data availability

Raw EEG data are not deposited in a public repository because they contain controlled human-participant information. Requests for de-identified EEG will be considered under participant consent, institutional ethics requirements, and applicable data-use conditions; the re-identification key will not be shared.

The copyrighted cartoon and poetry recordings cannot be redistributed without permission. Group-level results, null distributions, figure source data, stimulus timing annotations, and analysis code will be deposited in a public repository before publication. Participant-level derived measures will be released only if public sharing is consistent with consent and ethics approval.

## Code availability

Custom MATLAB and Python code used can be archived on the Open Science Framework (OSF):https://osf.io/wj7ty/overview?view_only=5333630ab3354bdbb36f024d27d0b947

## Author contributions

J.W. conceived the study, collected EEG data, performed formal analyses, prepared the original draft and revised the manuscript. W.Z. collected clinical and EEG data and contributed to the original draft. H.W. collected EEG data and performed formal analyses. M.W. and T.M. collected clinical data. A.C. provided clinical and project supervision. F.W. and L.K. supervised the work, reviewed and edited the manuscript. S.Y. and X.W.supervised the work, reviewed and edited the manuscript and acquired funding. All authors reviewed and approved the final manuscript and accept responsibility for its content.

## Competing interests

The authors declare no competing interests.

## Notes

### Competing Interest Statement

The authors have declared no competing interest.

