## Supplementary for "Shared dominant and distinct higher-order neural response patterns in autism during naturalistic viewing": Supplementary_Information_NeuroImage.docx

**Supplementary Methods**

**Audiovisual stimulus-feature extraction**

We extracted auditory and visual descriptors to characterize stimulus properties associated with time-resolved ISC during cartoon viewing (Hu and Mohsenzadeh, 2025; Liang et al., 2018).

Auditory features

Envelope dynamics were computed in eight logarithmically spaced bands from 50 to 8,000 Hz using fourth-order Butterworth filters. The broadband envelope was defined as the mean amplitude envelope across bands. Spectral centroid and spectral flux described timbral content and frame-to-frame spectral change. A 64-bin Mel representation was aggregated into five contiguous Mel-band groups for modelling.

Pitch was estimated with the full CREPE model (Kim et al., 2018) using a 10 ms hop and a frequency range of 50–600 Hz. Estimates with periodicity below 0.5 were set to zero, and the remaining positive estimates defined voiced intervals. Speech activity was identified using Silero VAD (Team, 2024) detection. Source separation used the pretrained Hybrid Transformer Demucs (htdemucs) model (Rouard et al., 2022), from which source-specific root-mean-square amplitude envelopes were calculated and normalized. These measures were treated as estimated source amplitudes rather than class probabilities.

Speech was transcribed using Whisper large-v3 through WhisperX (Bain et al., 2023a). Word timing was refined with a Chinese wav2vec2 forced-alignment model when available (Bain et al., 2023a); transcription-segment timestamps were retained when forced alignment failed. Speech rate was calculated from timestamped transcript units within a centred 0.5-s window. An exploratory GPT-2-derived descriptor quantified token-level negative log probability, and transcript sentiment was estimated from normalized positive and negative dictionary counts (Bain et al., 2023b; Hu and Liu, 2004; Radford et al., 2022).

Visual features

Video frames were processed sequentially with OpenCV (Bradski and Kaehler, 2008). Motion energy was calculated as the mean magnitude of dense Farnebäck optical flow between consecutive frames (Farnebäck, 2003). Static visual descriptors included mean luminance, luminance standard deviation, spatial-frequency content, scene-change indicators and a stimulus-specific colour measure. Static saliency maps were generated using OpenCV StaticSaliencyFineGrained (Montabone and Soto, 2010). Extracted measures included mean and peak saliency, saliency variability, total saliency energy and saliency entropy. Otsu thresholding and connected-component analysis additionally yielded the number of salient regions, the area of the largest salient region, its proportion of frame area and its centroid coordinates (Otsu, 1979).

**Prediction of ISC dynamics**

We next tested whether the measured stimulus descriptors predicted ISC separately for each group and component by several models.

Conventional regression models

We evaluated linear and regularized regression, tree-based and ensemble methods, nearest-neighbour and support-vector regression, and other models. Model performance was assessed using five expanding-window cross-validation splits, with earlier observations used for training and the immediately subsequent block used for testing. All preprocessing and feature standardization required by a model were estimated within the corresponding training fold and applied unchanged to the held-out data. Performance was summarized as the mean fold-specific R² and mean squared error. For descriptive visualization, the best-performing model for each group–component combination was refitted to the complete time series. Regression coefficients and available tree-based importance measures were used to summarize fitted feature contributions. These full-series fits were not used to estimate held-out predictive performance.

Deep sequence models

Temporal convolutional networks and long short-term memory networks were implemented (Hochreiter and Schmidhuber, 1997; Bai et al., 2018) to test whether explicit modelling of temporal dependencies improved prediction.

Models were trained separately for each group and component using chronological training, validation and test partitions containing 70%, 15% and 15% of the time series, respectively. Input sequences contained ten consecutive observations, corresponding to approximately 2 s of ISC-aligned audiovisual features.

Both synchronous and lag-adjusted feature representations were evaluated. For lag-adjusted analyses, each feature was shifted according to the lag producing its largest absolute cross-correlation with ISC within ±2 s before sequence construction. Lag-adjusted models were therefore interpreted descriptively as a sensitivity analysis of temporal feature alignment, whereas synchronous models provided the primary held-out predictive estimates.

Feature and target normalization parameters were estimated using the training partition only. Models were optimized with Adam and early stopping based on validation loss (Kingma and Ba, 2017). Performance was evaluated in the held-out test partition using R² and mean squared error after inverse transformation.

**Internally validated cohort discrimination**

We tested whether cartoon-derived neural features separated the sampled ASD and TD groups using participant-level internal validation. The outer validation loop left one participant out. Within each training fold, RCA was fitted independently in the autism and typically developing training participants. Training and test correlations were constructed with training-only group reference signals, and scaling parameters were estimated from the training data. A ridge-logistic classifier (*λ* = 1; uniform prior) then produced one out-of-fold probability for the typically developing group. ROC AUC, accuracy, balanced accuracy, sensitivity for the typically developing group, specificity for the autism group, Brier score and confusion counts were reported with stratified participant-bootstrap intervals and a fixed-score label permutation (Supplementary Table 2) (Brier, 1950). This analysis quantified within-sample cohort discrimination rather than diagnostic performance.

**Supplementary Table 1. Participant-level missing-data summary.**

| Group | n | Raw missing median | Raw missing maximum | Analysis missing median | Analysis missing maximum | Shared seconds |
| --- | --- | --- | --- | --- | --- | --- |
| ASD | 20 | 0.262% | 27.795% | 0.311% | 26.474% | 492.21 |
| TD | 20 | 0.144% | 2.789% | 0.232% | 1.967% | 492.21 |

Note. Missing fractions were calculated per participant before and after restriction by all participants.

**Supplementary Table 2. Participant-bootstrap stability of matched activation patterns.**

| Rank | Observed cross-group \|*r*\| | Cross-group 95% interval | Cross-group median | ASD 2.5th percentile | ASD median | TD 2.5th percentile | TD median |
| --- | --- | --- | --- | --- | --- | --- | --- |
| RC1 | 0.945 | 0.174 to 0.945 | 0.716 | 0.262 | 0.840 | 0.687 | 0.983 |
| RC2 | 0.483 | 0.050 to 0.901 | 0.470 | 0.056 | 0.455 | 0.164 | 0.737 |
| RC3 | 0.416 | 0.022 to 0.802 | 0.348 | 0.031 | 0.345 | 0.041 | 0.448 |

Note. Participants were resampled separately within group for 1,000 bootstrap resamples. RCA was refitted in each sample, and components were matched to the full-sample solutions. Cross-group values summarize matched ASD-to-TD correspondence; within-group values summarize recovery of the corresponding full-sample pattern.

**Supplementary Table 3. Group-specific ISC contrasts in separately optimized group solutions.**

| Rank | ASD mean (SEM) | TD mean (SEM) | *z* | FDR *q* |
| --- | --- | --- | --- | --- |
| RC1 | 0.0195 (0.0017) | 0.0517 (0.0039) | -4.86 | <0.001 |
| RC2 | 0.0034 (0.0006) | 0.0203 (0.0014) | -5.21 | <0.001 |
| RC3 | 0.0026 (0.0005) | 0.0147 (0.0013) | -4.96 | <0.001 |

**Supplementary Table 4. Missing-data and duration sensitivity of group differences and map correspondence.**

| Missing mode | Duration | Segment | Rank | ASD ISC | TD ISC | ASD minus TD | Matched \|r\| |
| --- | --- | --- | --- | --- | --- | --- | --- |
| zero | 100% | full | RC1 | 0.0225 | 0.0544 | -0.0319 | 0.945 |
| zero | 100% | full | RC2 | 0.0079 | 0.0254 | -0.0174 | 0.483 |
| zero | 100% | full | RC3 | 0.0069 | 0.0188 | -0.0118 | 0.416 |
| linear | 100% | full | RC1 | 0.0219 | 0.0545 | -0.0327 | 0.948 |
| linear | 100% | full | RC2 | 0.0081 | 0.0254 | -0.0173 | 0.536 |
| linear | 100% | full | RC3 | 0.0078 | 0.0187 | -0.0109 | 0.509 |
| zero | 50% to 75% | start/centre/end | RC1 | 0.0224 to 0.0258 | 0.0530 to 0.0653 | -0.0395 to -0.0280 | 0.275 to 0.961 |
| zero | 50% to 75% | start/centre/end | RC2 | 0.0087 to 0.0129 | 0.0261 to 0.0306 | -0.0188 to -0.0137 | 0.376 to 0.739 |
| zero | 50% to 75% | start/centre/end | RC3 | 0.0082 to 0.0109 | 0.0169 to 0.0232 | -0.0134 to -0.0078 | 0.144 to 0.839 |
| linear | 50% to 75% | start/centre/end | RC1 | 0.0216 to 0.0249 | 0.0529 to 0.0656 | -0.0407 to -0.0285 | 0.942 to 0.962 |
| linear | 50% to 75% | start/centre/end | RC2 | 0.0087 to 0.0126 | 0.0262 to 0.0307 | -0.0192 to -0.0139 | 0.285 to 0.726 |
| linear | 50% to 75% | start/centre/end | RC3 | 0.0085 to 0.0110 | 0.0169 to 0.0230 | -0.0124 to -0.0076 | 0.166 to 0.626 |

Note. Zero replacement matches the implemented primary pipeline; linear interpolation is the missing-data sensitivity mode. The ASD-minus-TD direction remained negative at every rank and in every segment. The full-record RC1 map correspondence was stable across missing-data modes. Some shorter segments produced lower map correspondence, showing that spatial estimates depend on the analysed interval.

Supplementary Table 5. Descriptive stimulus-feature values within RC1 intervals showing greater TD than ASD ISC.

| Time window (s) | 17-19 | 26-27 | 103-104 | 125-126 | 133-134 | 140-142 | 148-150 | 156-158 | 175-176 | 184-185 | 209-211 | 238-239 | 277-278 | 316-317 | 325-329 | 355-357 | 447-448 | 458-461 |
| --- | --- | --- | --- | --- | --- | --- | --- | --- | --- | --- | --- | --- | --- | --- | --- | --- | --- | --- |
| Panel A. Acoustic features | | | | | | | | | | | | | | | | | | |
| env mean | 0.126 | -1.847 | -0.124 | 1.325 | 2.209 | 1.658 | -1.033 | 0.401 | -0.113 | -1.711 | -0.187 | 0.447 | 0.146 | -0.227 | 0.13 | -0.501 | -0.047 | -0.653 |
| centroid | 0.654 | 1.217 | 1.338 | -1.401 | -0.512 | -0.465 | -1.354 | -0.523 | 0.943 | 2.231 | 0.89 | 0.519 | -0.585 | -0.803 | -0.578 | -1.197 | -0.179 | -0.196 |
| flux | 0.567 | -1.906 | 0.621 | 0.478 | 1.906 | 1.755 | -1.359 | -0.295 | -0.699 | -1.793 | 0.258 | 0.594 | 0.485 | 0.014 | -0.099 | -0.25 | 0.259 | -0.536 |
| f0 | 1.742 | -0.784 | 1.558 | -0.418 | -1.099 | 0.807 | -0.675 | -0.681 | -0.59 | -1.312 | 2.138 | -0.173 | -0.975 | -0.244 | 0.476 | -0.266 | 0.908 | -0.411 |
| voicing | 1.4 | -1.291 | 1.102 | 0.161 | -1.774 | 0.925 | 0.163 | -0.227 | 0.116 | -2.126 | 1.649 | -0.122 | -0.949 | -0.372 | 0.494 | 0.336 | 0.617 | -0.104 |
| speech prob | 0.416 | -1.069 | 0.682 | -1.189 | -0.22 | 0.518 | -2.178 | 0.412 | 0.191 | -2.226 | 0.149 | 0.988 | 0.988 | 0.988 | 0.808 | -0.373 | 0.229 | 0.888 |
| music prob | 0.076 | -0.607 | -0.593 | 3.38 | 1.564 | -0.485 | -0.449 | -0.248 | 0.454 | -0.091 | -0.584 | -0.542 | -0.599 | -0.363 | 0.775 | -0.475 | -0.607 | -0.607 |
| sfx prob | -0.763 | -0.807 | -0.791 | 1.808 | 1.46 | -0.766 | 0.78 | 1.732 | 1.637 | -0.798 | -0.785 | -0.08 | -0.777 | -0.23 | 0.576 | -0.698 | -0.707 | -0.792 |
| env band 1 | -0.471 | -0.701 | -0.592 | 2.615 | 2.634 | -0.022 | -0.451 | 0.668 | 0.01 | -0.621 | -0.586 | -0.506 | -0.052 | -0.576 | 0.4 | -0.628 | -0.628 | -0.493 |
| env band 2 | -0.401 | -1.071 | -0.992 | 2.857 | 1.341 | 0.055 | 0.011 | 0.681 | 1.17 | -1.004 | -1.013 | -0.508 | 0.708 | -0.416 | -0.092 | -0.136 | -0.919 | -0.272 |
| env band 3 | -1.087 | -1.361 | -1.065 | 1.96 | 0.56 | 1.054 | -0.158 | 0.579 | -0.178 | -1.449 | -1.341 | 0.752 | 1.336 | 0.846 | 0.29 | 0.321 | -1.01 | -0.05 |
| env band 4 | 0.212 | -2.047 | -0.7 | 1.794 | 1.077 | 1.212 | -0.649 | 0.941 | -0.015 | -2.004 | 0.103 | 0.781 | 0.267 | 0.057 | 0.388 | 0.116 | -0.955 | -0.576 |
| env band 5 | 0.929 | -1.414 | 0.679 | -0.292 | 1.666 | 1.696 | -1.214 | 0.085 | -0.696 | -1.364 | 0.908 | 0.019 | -0.549 | -0.63 | -0.064 | -0.505 | 1.609 | -0.861 |
| env band 6 | 0.33 | -1.241 | 0.244 | -0.374 | 2.551 | 2.335 | -1.094 | -0.196 | -0.662 | -1.093 | 0.452 | 0.268 | -0.447 | -0.46 | 0.071 | -0.659 | 0.302 | -0.326 |
| env band 7 | 0.548 | -1.523 | 0.51 | 0.302 | 2.438 | 1.69 | -1.358 | -0.291 | -0.123 | -1.163 | -0.626 | 0.77 | -0.227 | 0.246 | -0.061 | -1.05 | 0.562 | -0.642 |
| env band 8 | 0.538 | -1.528 | 1.679 | -0.127 | 1.372 | 0.577 | -1.379 | -0.102 | 0.968 | -1 | 0.334 | 1.94 | -0.289 | -0.309 | -0.048 | -1.157 | -0.735 | -0.735 |
| mel band 1 | -0.209 | -2.765 | -0.418 | 1.315 | 1.207 | 0.583 | 0.233 | 0.952 | 0.624 | -1.526 | -0.96 | 0.408 | 0.67 | 0.502 | 0.65 | -0.337 | -0.763 | -0.163 |
| mel band 2 | 0.253 | -3.123 | 0.482 | 0.367 | 1.087 | 1.267 | -0.691 | 0.776 | 0.264 | -1.57 | -0.286 | 0.758 | 0.23 | 0.146 | 0.687 | -0.266 | -0.004 | -0.376 |
| mel band 3 | 0.382 | -3.094 | 0.633 | 0.327 | 1.223 | 1.409 | -1.058 | 0.436 | 0.211 | -1.173 | -0.256 | 0.858 | 0.268 | 0.059 | 0.552 | -0.587 | 0.001 | -0.192 |
| mel band 4 | 0.491 | -2.994 | 0.625 | 0.693 | 1.096 | 1.194 | -1.134 | 0.304 | 0.643 | -0.936 | -0.26 | 0.932 | 0.399 | 0.128 | 0.274 | -1.17 | -0.002 | -0.282 |
| mel band 5 | 0.622 | -2.782 | 1.102 | 0.302 | 1.081 | 1.005 | -1.23 | 0.452 | 0.94 | -0.764 | 0.14 | 0.96 | 0.21 | -0.066 | 0.296 | -1.276 | -0.566 | -0.423 |
| Panel B. Linguistic and semantic features | | | | | | | | | | | | | | | | | | |
| speech rate | 1.442 | -1.153 | 0.382 | -0.668 | -0.468 | 0.379 | -1.153 | -0.636 | -1.152 | -1.153 | 0.327 | 0.611 | 1.913 | 1.151 | -0.618 | 0.639 | -1.143 | 1.299 |
| surprisal | -0.124 | -1.547 | 0.285 | -0.47 | -0.947 | -0.014 | -1.55 | 0.378 | -1.458 | 1.055 | 0.226 | -0.3 | 1.165 | 1.166 | 1.166 | 1.14 | -1.326 | 1.156 |
| valence | -0.716 | -0.716 | -2.495 | 1.063 | 1.063 | 1.05 | -0.716 | 0.667 | -0.665 | -0.361 | 0.45 | -1.208 | -0.462 | 1.063 | 1.063 | 0.47 | -0.612 | 1.063 |
| Panel C. Visual features | | | | | | | | | | | | | | | | | | |
| motion energy | -0.987 | -1.001 | -0.941 | 0.583 | -0.089 | -0.779 | -0.485 | -0.813 | 0.918 | -0.668 | -0.703 | -0.101 | 1.343 | 1.784 | 1.242 | -0.615 | 2.02 | -0.709 |
| brightness | -0.109 | -0.105 | -0.454 | 0.175 | -0.188 | -0.056 | 0.612 | -0.161 | -1.546 | -0.291 | -0.269 | 1.37 | -0.141 | 0.486 | 0.72 | -1.773 | -1.066 | 2.797 |
| contrast | -1.265 | -1.316 | -0.714 | -0.743 | -1.277 | -1.232 | -0.293 | -0.549 | 0.23 | 0.065 | -0.534 | 0.635 | 1.334 | 1.28 | 1.94 | 0.681 | 1.133 | 0.626 |
| spatial freq ratio | -1.11 | -1.06 | -1.142 | -0.952 | -1.237 | -0.121 | -0.654 | -0.167 | -0.011 | -0.541 | -0.908 | 1.071 | 1.772 | 0.257 | 1.115 | 1.013 | 1.579 | 1.096 |
| scene boundary | -0.74 | -0.74 | -0.74 | -0.74 | -0.74 | -0.74 | 0.318 | -0.74 | -0.74 | 0.185 | 0.186 | 1.726 | -0.74 | 2.034 | 0.548 | 0.185 | 2.216 | -0.74 |
| pink ratio | -0.746 | -0.754 | -0.071 | -0.951 | -0.568 | -0.351 | 0.343 | -0.757 | -1.258 | 0.214 | 2.113 | -0.031 | 2.58 | 1.149 | 0.044 | -0.268 | -0.82 | 0.132 |
| Panel D. Saliency features | | | | | | | | | | | | | | | | | | |
| saliency mean | -1.316 | -1.329 | -0.852 | -0.806 | -1.188 | -1.058 | -0.517 | 0.095 | 1.018 | 0.55 | -0.772 | 0.768 | 1.427 | 1.023 | 2.018 | -0.134 | 0.379 | 0.694 |
| saliency std | -1.273 | -1.408 | -0.667 | -0.418 | -1.113 | -1.322 | 0.153 | 0.469 | 0.658 | 1.184 | -0.867 | 0.979 | 1.857 | 1.447 | 1.116 | -0.319 | -0.202 | -0.275 |
| saliency energy | -1.142 | -1.189 | -0.817 | -0.701 | -1.062 | -1.109 | -0.342 | 0.073 | 0.876 | 0.864 | -0.862 | 0.841 | 1.808 | 1.218 | 1.936 | -0.405 | -0.076 | 0.088 |
| saliency entropy | -1.673 | -1.64 | -0.827 | -0.637 | -1.428 | -0.888 | -0.379 | 0.533 | 0.782 | 0.515 | -0.82 | 0.731 | 1.225 | 0.999 | 1.383 | 0.379 | 0.812 | 0.931 |
| num salient regions | -0.863 | -0.905 | -1.047 | -0.787 | -0.949 | 0.144 | -1.415 | 1.597 | 2.072 | -0.674 | -0.953 | 0.428 | 1.029 | -0.317 | 1.165 | 0.237 | 0.801 | 0.438 |
| max region area | -1.396 | -1.432 | -0.508 | -1.085 | -0.737 | -0.792 | -0.29 | -0.869 | 1.897 | 1.443 | -0.151 | 0.214 | 0.159 | 0.806 | -0.03 | 1.912 | 0.192 | 0.665 |
| max region ratio | -1.396 | -1.432 | -0.508 | -1.085 | -0.737 | -0.792 | -0.29 | -0.869 | 1.897 | 1.443 | -0.151 | 0.214 | 0.159 | 0.806 | -0.03 | 1.912 | 0.192 | 0.665 |
| max region centroid x | -1.345 | -1.195 | -0.979 | 1.532 | -0.861 | -0.458 | 1.035 | 0.258 | 0.798 | 0.863 | 0.965 | 1.372 | -1.156 | 1.109 | -0.368 | -0.056 | -1.57 | 0.057 |
| max region centroid y | 0.06 | 1.058 | 0.751 | -0.924 | 0.236 | -0.134 | -0.511 | -2.535 | 0.92 | -0.755 | 0.377 | -0.044 | -1.696 | -0.179 | 1.17 | 0.517 | 0.079 | 1.609 |
| Note. Values are descriptive Z scores for stimulus features within temporal clusters where TD ISC exceeded ASD ISC. Positive and negative values indicate values above and below the stated normalization reference, respectively. | | | | | | | | | | | | | | | | | | |

Supplementary Table 6. Descriptive stimulus-feature values within RC2 intervals showing greater TD than ASD ISC.

| Time window (s) | 36-38 | 38-40 | 159-160 | 176-177 | 228-229 | 238-240 | 243-244 | 252-253 | 270-272 | 288-289 | 300-301 | 312-314 | 416-417 |
| --- | --- | --- | --- | --- | --- | --- | --- | --- | --- | --- | --- | --- | --- |
| Panel A. Acoustic features | | | | | | | | | | | | | |
| env mean | -1.750 | 0.236 | -0.146 | -0.613 | -0.032 | 0.726 | 2.533 | -1.522 | -0.347 | -0.157 | 0.386 | 0.173 | 0.876 |
| centroid | 0.446 | 0.102 | -0.903 | 2.385 | -0.875 | 0.692 | 0.411 | -0.914 | -0.940 | -0.799 | -0.917 | -0.079 | 1.617 |
| flux | -1.656 | 0.135 | -0.524 | -1.095 | -1.133 | 1.049 | 1.616 | -1.277 | 0.133 | 0.178 | 0.589 | 0.875 | 1.381 |
| f0 | -1.237 | -0.630 | 1.755 | -1.055 | 1.066 | -0.472 | 0.733 | -1.108 | 0.742 | -0.600 | -0.327 | 0.763 | -1.057 |
| voicing | -1.684 | 0.181 | 1.545 | -0.542 | 1.895 | -0.514 | 0.340 | -0.909 | 0.546 | -0.157 | -0.758 | 0.658 | -1.336 |
| speech prob | -1.821 | -0.432 | -1.783 | -1.004 | -0.028 | 1.242 | 1.040 | -0.573 | 0.447 | 0.921 | 0.584 | 1.241 | -0.373 |
| music prob | -0.525 | -0.508 | -0.416 | 0.345 | -0.262 | -0.388 | 1.490 | -0.534 | -0.532 | -0.532 | -0.128 | -0.530 | 3.051 |
| sfx prob | -0.689 | 1.672 | 0.884 | 0.776 | 2.441 | -0.474 | -0.682 | -0.789 | -0.222 | -0.777 | -0.755 | -0.639 | -0.661 |
| env band 1 | -0.365 | -0.332 | -0.299 | -0.191 | -0.308 | -0.184 | 3.592 | -0.375 | -0.344 | -0.292 | -0.066 | -0.319 | -0.161 |
| env band 2 | -1.396 | 1.757 | 1.540 | 1.316 | 0.181 | -0.282 | 1.059 | -0.895 | -0.568 | -0.047 | 0.051 | -0.763 | -0.902 |
| env band 3 | -1.629 | 0.753 | -0.611 | -0.846 | -0.314 | 1.252 | 0.118 | -1.407 | 1.025 | 0.090 | 2.033 | -0.054 | 0.408 |
| env band 4 | -1.649 | -0.728 | 0.547 | -0.841 | 1.752 | 0.590 | 1.448 | -1.641 | 0.140 | 0.700 | 0.206 | 0.579 | -0.401 |
| env band 5 | -1.442 | -0.090 | 0.716 | -1.203 | 0.436 | 0.227 | 2.167 | -0.488 | -0.151 | 0.515 | -1.332 | 0.314 | -0.966 |
| env band 6 | -1.292 | 1.422 | -0.587 | -1.061 | -0.249 | 0.554 | 0.207 | -0.954 | -0.556 | -0.891 | 2.284 | 1.074 | 0.180 |
| env band 7 | -0.647 | -0.431 | -0.860 | -0.332 | -0.656 | 0.569 | 1.857 | -1.106 | -0.722 | -0.172 | -0.541 | 0.274 | 2.473 |
| env band 8 | -0.551 | -0.325 | -0.603 | 0.434 | -0.659 | 0.847 | 0.532 | -0.833 | -0.517 | -0.567 | -0.227 | -0.133 | 3.154 |
| mel band 1 | -2.464 | 0.062 | 0.695 | 0.033 | 0.727 | 0.878 | 1.116 | -2.073 | 0.326 | 0.219 | 0.114 | 0.248 | 0.484 |
| mel band 2 | -2.267 | -0.288 | 0.421 | -0.086 | 0.727 | 1.122 | 1.220 | -1.985 | 0.314 | 0.184 | -0.630 | 0.605 | 0.694 |
| mel band 3 | -1.735 | 0.031 | 0.042 | 0.163 | 0.532 | 1.265 | 1.117 | -2.438 | -0.100 | -0.677 | 0.317 | 0.738 | 0.872 |
| mel band 4 | -1.643 | -0.094 | -0.275 | 0.577 | 0.072 | 1.068 | 1.543 | -2.113 | -0.336 | -0.220 | -0.619 | 0.690 | 1.367 |
| mel band 5 | -1.582 | -0.237 | -0.161 | 1.133 | -0.138 | 1.165 | 1.203 | -1.917 | -0.300 | -0.401 | -0.483 | 0.512 | 1.643 |
| Panel B. Linguistic and semantic features | | | | | | | | | | | | | |
| speech rate | -0.503 | -0.629 | -0.543 | -0.992 | -0.992 | 1.189 | -0.975 | 0.204 | 1.286 | 1.433 | -0.482 | 2.037 | -0.351 |
| surprisal | -0.416 | -0.801 | -0.200 | -1.913 | 0.900 | -0.217 | 0.900 | 0.900 | 0.900 | 0.900 | 0.887 | 0.900 | -1.231 |
| valence | -0.259 | -0.259 | 1.341 | -0.255 | 1.798 | -1.006 | -1.493 | -1.493 | -0.259 | 0.035 | 0.035 | 1.798 | -0.005 |
| Panel C. Visual features | | | | | | | | | | | | | |
| motion energy | -0.740 | -0.691 | -0.571 | 1.578 | -0.664 | 0.916 | 2.315 | -0.793 | -0.775 | -0.555 | -0.389 | -0.453 | -0.390 |
| brightness | 0.005 | 0.027 | -0.133 | -1.337 | -0.994 | 1.057 | 0.648 | 0.941 | -0.027 | 0.564 | 1.523 | 0.642 | -2.318 |
| contrast | -1.949 | -1.854 | -1.207 | 0.065 | -0.030 | 0.277 | -0.275 | 0.523 | 1.008 | 1.266 | 0.334 | 0.153 | 1.434 |
| spatial freq ratio | -1.458 | -1.401 | -1.275 | -0.639 | -0.255 | -0.025 | -0.153 | 1.384 | 0.836 | 1.765 | 0.531 | -0.716 | 1.075 |
| scene boundary | -0.796 | -0.796 | 0.842 | -0.796 | -0.655 | 2.486 | -0.796 | -0.796 | -0.796 | -0.635 | 0.845 | 0.024 | 0.842 |
| pink ratio | -0.912 | -0.912 | 0.145 | -1.533 | -0.419 | -0.601 | 0.040 | -0.133 | 1.362 | 1.076 | 0.011 | 0.944 | 2.059 |
| Panel D. Saliency features | | | | | | | | | | | | | |
| saliency mean | -1.870 | -1.832 | -1.189 | 0.594 | 0.697 | 0.119 | -0.150 | 1.178 | 0.358 | 1.530 | 0.765 | -0.318 | 0.454 |
| saliency std | -2.085 | -1.680 | -0.669 | -0.097 | 0.333 | 0.329 | 0.824 | 1.599 | -0.053 | 1.394 | 0.613 | 0.261 | -0.041 |
| saliency energy | -1.699 | -1.578 | -1.042 | 0.200 | 0.475 | 0.086 | 0.176 | 1.644 | 0.013 | 1.847 | 0.736 | -0.232 | 0.092 |
| saliency entropy | -2.096 | -2.111 | -1.176 | 0.670 | 0.555 | 0.370 | -0.014 | 0.820 | 0.571 | 0.998 | 0.643 | -0.110 | 0.622 |
| num salient regions | -1.481 | -1.240 | -0.718 | 0.925 | 0.278 | -0.185 | -0.620 | 2.037 | 0.114 | 0.750 | 1.356 | -0.997 | -0.750 |
| max region area | -0.744 | -1.523 | -0.921 | 2.244 | 0.911 | -0.586 | 0.878 | 1.340 | 0.035 | -0.179 | 0.298 | -0.282 | -1.069 |
| max region ratio | -0.744 | -1.523 | -0.921 | 2.244 | 0.911 | -0.586 | 0.878 | 1.340 | 0.035 | -0.179 | 0.298 | -0.282 | -1.069 |
| max region centroid x | -1.302 | -1.306 | -0.619 | 0.375 | 1.172 | 0.861 | -0.319 | 0.131 | 1.202 | -1.653 | 0.783 | 0.156 | 1.463 |
| max region centroid y | 0.628 | -0.155 | -0.822 | -0.308 | -1.489 | -0.559 | 1.626 | 1.894 | -0.343 | -0.295 | 1.391 | 0.307 | -0.771 |
| Note. Values are descriptive Z scores for stimulus features within temporal clusters where TD ISC exceeded ASD ISC. Positive and negative values indicate values above and below the stated normalization reference, respectively. | | | | | | | | | | | | | |

Supplementary Table 7. Descriptive stimulus-feature values within RC3 intervals showing greater TD than ASD ISC.

| Time window (s) | 126-128 | 174-176 | 247-249 | 314-315 | 426-427 | 458-460 | 462-464 | 478-480 | 489-491 |
| --- | --- | --- | --- | --- | --- | --- | --- | --- | --- |
| Panel A. Acoustic features | | | | | | | | | |
| env mean | 2.547 | -0.125 | 0.142 | 0.049 | 0.105 | -0.879 | -1.13 | -0.638 | -0.07 |
| centroid | -1.772 | 0.896 | 0.363 | -0.267 | -0.172 | 0.146 | 1.648 | 0.511 | -1.353 |
| flux | 2.229 | -0.961 | 0.52 | 0.546 | 0.255 | -0.875 | -1.196 | -0.526 | 0.008 |
| f0 | 0.256 | -0.619 | 0.528 | 0.999 | -1.035 | -1.501 | 1.479 | -0.991 | 0.884 |
| voicing | 0.471 | -0.057 | -0.653 | 1.256 | -1.105 | -0.92 | 0.226 | -1.084 | 1.865 |
| speech prob | -1.581 | 0.805 | -0.433 | 0.954 | 0.575 | 0.79 | -0.395 | -1.659 | 0.944 |
| music prob | 1.202 | 0.147 | 2.175 | -0.764 | -0.752 | -0.767 | -0.665 | 0.189 | -0.766 |
| sfx prob | 0.987 | 2.332 | -0.655 | -0.183 | -0.704 | -0.724 | 0.349 | -0.677 | -0.725 |
| env band 1 | 1.867 | -0.251 | 1.296 | -0.712 | 0.907 | -0.708 | -0.889 | -0.671 | -0.838 |
| env band 2 | 2.355 | 0.538 | -0.495 | -0.587 | 0.352 | -0.472 | -1.296 | -0.683 | 0.287 |
| env band 3 | 2.199 | -0.601 | -0.139 | 0.338 | 0.389 | -0.679 | -1.731 | 0.249 | -0.025 |
| env band 4 | 2.196 | 0.222 | 0.358 | 0.458 | -0.541 | -0.861 | -1.395 | -0.816 | 0.38 |
| env band 5 | 2.591 | -0.176 | -0.23 | 0.355 | -0.125 | -0.865 | -0.075 | -1.068 | -0.407 |
| env band 6 | 2.478 | -0.686 | 0.111 | 0.073 | -0.653 | -0.397 | -0.827 | -0.791 | 0.692 |
| env band 7 | 1.99 | -0.373 | 0.495 | 0.256 | -0.636 | -1.924 | 0.621 | -0.271 | -0.158 |
| env band 8 | 0.776 | 0.935 | 1.325 | -0.014 | 0.935 | -1.44 | -0.322 | -0.705 | -1.49 |
| mel band 1 | 1.802 | 0.951 | -0.212 | 0.052 | 0.041 | -0.533 | -1.981 | -0.601 | 0.482 |
| mel band 2 | 1.956 | 0.647 | -0.439 | 0.559 | 0.193 | -0.791 | -1.763 | -0.636 | 0.274 |
| mel band 3 | 1.84 | 0.443 | -0.076 | 0.298 | -0.609 | -0.757 | -1.714 | -0.51 | 1.086 |
| mel band 4 | 1.718 | 0.906 | -0.227 | 0.465 | -0.077 | -1.334 | -1.606 | -0.461 | 0.617 |
| mel band 5 | 1.686 | 1.388 | 0.33 | 0.572 | -0.373 | -1.164 | -1.189 | -0.854 | -0.397 |
| Panel B. Linguistic and semantic features | | | | | | | | | |
| speech rate | 0.025 | -1.237 | 0.628 | 0.979 | 0.062 | 0.446 | -1.755 | -0.685 | 1.538 |
| surprisal | -0.839 | -2.568 | 0.521 | 0.521 | 0.521 | 0.514 | 0.521 | 0.521 | 0.289 |
| valence | 0.6 | -1.028 | -2.43 | 0.6 | -0.031 | 0.6 | 0.6 | 0.6 | 0.491 |
| Panel C. Visual features | | | | | | | | | |
| motion energy | 0.578 | 0.99 | -0.414 | -0.526 | 2.22 | -0.584 | -0.361 | -0.835 | -1.069 |
| brightness | -0.385 | -0.932 | 1.199 | -0.244 | -2.192 | 0.795 | 0.541 | 0.697 | 0.52 |
| contrast | -1.641 | -1.3 | -0.159 | 0.133 | 2.006 | -0.237 | 0.5 | 0.336 | 0.362 |
| spatial freq ratio | -1.385 | -0.951 | -0.666 | -0.507 | 1.35 | -0.02 | -0.165 | 1.836 | 0.508 |
| scene boundary | -0.946 | 0.06 | -0.051 | 0.06 | 2.502 | -0.946 | 0.06 | 0.205 | -0.946 |
| pink ratio | -0.764 | -0.885 | -0.619 | 0.784 | -0.065 | -0.095 | 2.446 | -0.8 | -0.002 |
| Panel D. Saliency features | | | | | | | | | |
| saliency mean | -2.492 | -0.521 | 0.776 | -0.073 | 0.662 | -0.237 | 0.257 | 0.926 | 0.701 |
| saliency std | -1.666 | 0.259 | 0.548 | 1.38 | -0.078 | -1.767 | 0.299 | 0.189 | 0.835 |
| saliency energy | -2.26 | -0.249 | 0.783 | 0.531 | 0.357 | -1.115 | 0.207 | 0.909 | 0.835 |
| saliency entropy | -2.463 | -0.929 | 0.632 | 0.038 | 0.69 | 0.224 | 0.41 | 0.663 | 0.734 |
| num salient regions | -1.216 | 0.433 | 0.338 | -1.002 | -0.278 | -0.392 | -0.865 | 2.12 | 0.862 |
| max region area | -1.338 | 2.223 | -0.281 | 0.106 | -0.041 | 0.946 | -1.006 | -0.095 | -0.513 |
| max region ratio | -1.338 | 2.223 | -0.281 | 0.106 | -0.041 | 0.946 | -1.006 | -0.095 | -0.513 |
| max region centroid x | -0.564 | -0.979 | -0.856 | 1.872 | 0.508 | -0.808 | 1.355 | -0.812 | 0.284 |
| max region centroid y | -1.536 | 1.434 | 1.184 | -0.492 | -0.68 | 1.377 | -0.511 | -0.294 | -0.482 |
| Note. Values are descriptive Z scores for stimulus features within temporal clusters where TD ISC exceeded ASD ISC. Positive and negative values indicate values above and below the stated normalization reference, respectively. | | | | | | | | | |

Supplementary Table 8. Direct held-out comparison of separate and pooled RCA during poetry listening.

| Estimand | Separate - pooled Fisher *z* ISC | 95% CI | Refitted permutation *p* | max-T FWER *p* |
| --- | --- | --- | --- | --- |
| Primary mean across RC1-RC3 | 0.0015 | [-0.0082, 0.0116] | 0.239 | Not applicable |
| RC1 | 0.0033 | Not estimated | 0.417 | 0.596 |
| RC2 | -0.0012 | Not estimated | 0.484 | 0.869 |
| RC3 | 0.0025 | Not estimated | 0.136 | 0.658 |

**Note.** Values are participant-paired differences in held-out Fisher-z ISC. The primary estimand averaged RC1-RC3. One-sided inference used 999 group-label permutations with separate and pooled RCA refitted after every shuffle. The primary confidence interval used 5,000 group-stratified paired-participant bootstrap resamples. Component-family FWER *p* values used the maximum statistic across RC1-RC3.
**Supplementary Table 9.** Leakage-safe leave-one-participant-out cohort-discrimination metrics.

| Metric | Estimate | 95% CI low |
| --- | --- | --- |
| AUC | 0.905 | [0.795, 0.985] |
| Accuracy | 0.825 | [0.7, 0.925] |
| Balanced accuracy | 0.825 | [0.7, 0.925] |
| Sensitivity TD | 0.75 | [0.55, 0.9] |
| Specificity ASD | 0.9 | [0.75, 1.0] |
| Brier score | 0.150665 | [0.12, 0.19] |

**Note.** Metrics were calculated from one out-of-fold probability per participant (n = 40). Confidence intervals used stratified participant bootstrap resampling. Sensitivity denotes TD sensitivity and specificity denotes ASD specificity.

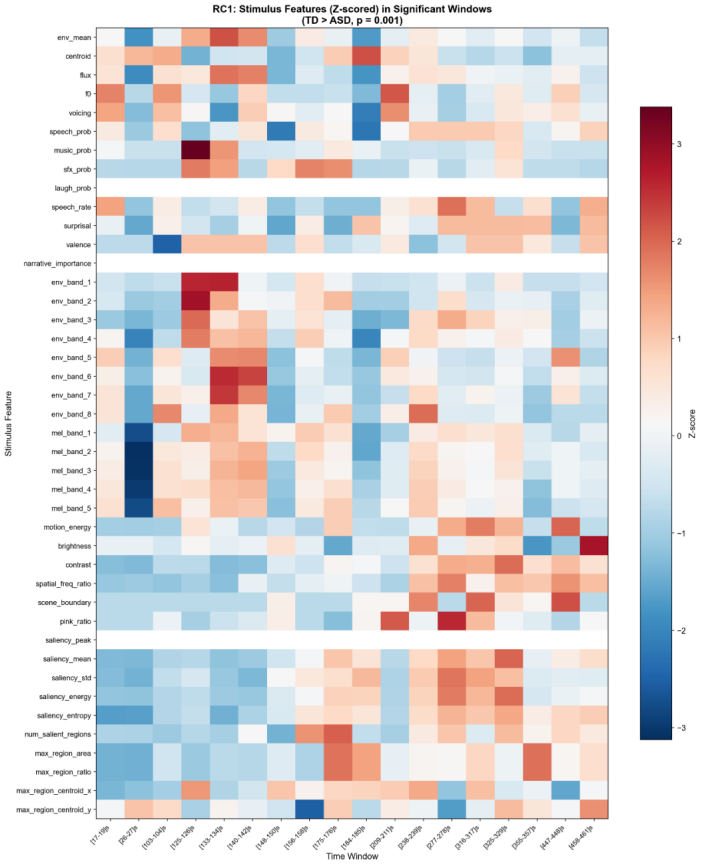

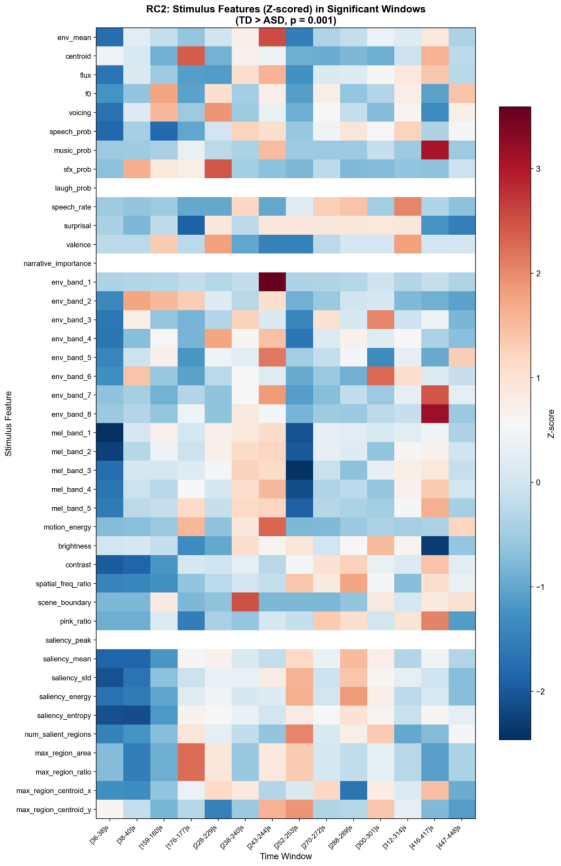

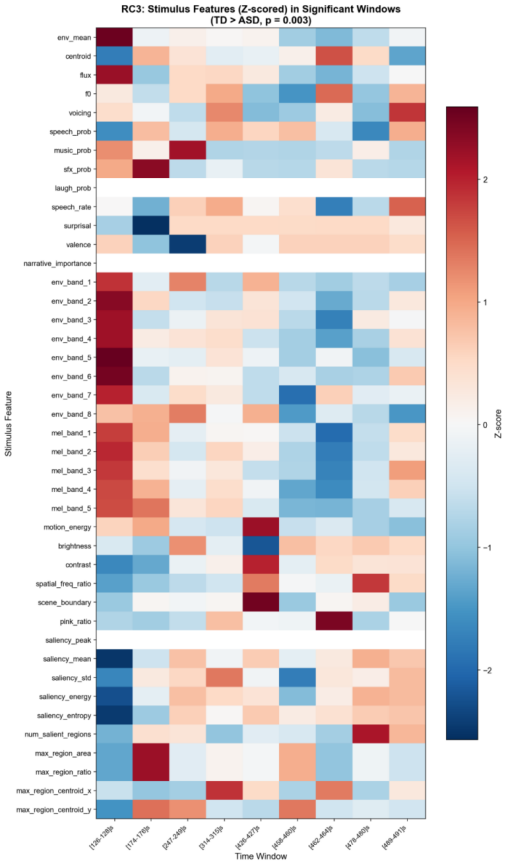

Supplementary Fig. 1 **Descriptive stimulus-feature profiles within TD-greater-than-ASD ISC intervals for RC1-RC3.** Heatmaps display descriptive feature values across temporal clusters in which TD ISC exceeded ASD ISC. Red and blue indicate values above and below the stated normalization reference.
